# Transcriptional and epigenomic landscape of a CSC-enriched paclitaxel-resistant ER+ breast cancer cell line

**DOI:** 10.64898/2026.12.10.772971

**Authors:** Thu H. Truong, Rebecca Anderson, Marygrace C. Trousdell, Kyla M. Hagen, Nuri A. Temiz, Marie L. Antony, Fatemah Iman Dewji, Klara E. Noble-Orcutt, Michael Ciccone, Noelle E. Gillis, Amy R. Dwyer, Zohar Sachs, Carol A. Lange, Camila O. dos Santos, Julie H. Ostrander

## Abstract

**Background:** Therapy resistance is a major clinical challenge in estrogen receptor-positive (ER+) breast cancer. Nuclear receptor (NR) coregulators PELP1 and SRC-3 exhibit nuclear and cytoplasmic functions that promote endocrine/chemotherapy resistance and breast cancer stem-like cell (CSC) phenotypes. We previously demonstrated that PELP1/SRC-3 cytoplasmic and nuclear complexes are enriched in therapy-resistant ER+ breast cancer. Here, we investigate how PELP1, SRC-3, ER, and progesterone receptor (PR) signaling cooperate to drive paclitaxel resistance (TaxR).

**Methods:** We utilized a TaxR MCF7 model enriched for CSCs. The mouse mammary intraductal (MIND) model was used to assess tumor growth and metastasis. We integrated RNA-seq, ATAC-seq, and CUT&RUN (targeting PELP1, SRC-3, ER, and PR) to characterize the epigenomic landscape. Phenotypic validation was performed using tumorsphere assays and siRNA-mediated knockdown.

**Results:** In vivo studies showed that TaxR MIND xenografts do not increase primary tumor burden, but do exhibit increased circulating tumor cells, indicative of higher metastatic potential. RNA-seq of TaxR CSC-enriched tumorspheres revealed upregulation of genes associated with paclitaxel resistance (e.g., ABC transporters, tubulins, Hippo signaling). Based on these genes, we identified a 20-gene signature associated with decreased recurrence-free and overall survival in clinical datasets using KM Plotter. Comparison with cytoplasmic PELP1 models identified 114 overlapping genes linked to NR signaling, inflammatory response, and epithelial-mesenchymal transition. CUT&RUN profiling identified enriched chromatin co-occupancy between PELP1 and SRC-3 in TaxR cells at selective regulatory regions. In contrast, mapping of PR occupancy defined a unique and non-overlapping genomic landscape, independent of PELP1/SRC-3, and enriched in a putative STAT1/3/5 DNA motif, suggesting an alternative transcriptional program linked to CSCs. RPPA and mass cytometry analysis confirmed upregulation of PR and STAT3 proteins in TaxR cells. Functional assays showed that both PR and STAT3 knockdown significantly inhibited tumorsphere formation, confirming their role in maintaining the CSC population.

**Conclusions:** Our findings suggest that PELP1 and SRC-3, in coordination with reprogrammed PR and STAT3 signaling, drive the epigenetic landscape of therapy-resistant ER+ breast cancer. This study identifies a critical coregulator axis promoting CSC expansion. Targeting these vulnerabilities offers a potential strategy to overcome therapy resistance and prevent metastasis.

## INTRODUCTION

Endocrine therapies are the standard of care for estrogen receptor positive (ER+) breast cancers. Although ER+ breast cancers respond well to endocrine therapies, acquired resistance can occur in up to 30-40% of patients who will develop recurrence and progress to metastatic disease (1). Treatment of metastatic ER+ breast cancer combines CDK4/6 or PI3K/AKT/mTOR pathway inhibitors with endocrine therapies, whereas chemotherapy is used in the neoadjuvant setting or to treat late-stage breast cancer once all other targeted therapeutic options have been exhausted. Resistance to these therapies occurs in most metastatic patients and ultimately emphasizes the need for alternative strategies to improve patient outcomes.

Therapy-resistant ER+ breast cancer can be attributed to several factors such as ER gain-of-function mutations (2), crosstalk with growth factor and signaling pathways (3), dysregulation of the cell cycle (4), and altered coregulator actions (5). For example, proline, glutamic acid, leucine rich protein 1 (PELP1) and steroid receptor coactivator 3 (SRC-3) function as essential coregulatory proteins to steroid hormone receptors (e.g., ER, progesterone receptor [PR], androgen receptor [AR]) in normal development and cancer (6). Overexpression of PELP1 and SRC-3 independently influence breast cancer biology through regulation of 1) proliferation, 2) apoptosis and autophagy, 3) migration, invasion, and metastasis, and 4) therapy resistance (6,7). PELP1 and SRC-3 both have essential nuclear and cytoplasmic functions, and prior studies have shown that cytoplasmic localization of SRC-3 is required for SRC-3 phosphorylation to enact its transcriptional coregulatory function (8,9). Cytoplasmic localization of PELP1 promotes endocrine therapy (i.e., tamoxifen; (10)) and chemotherapy (i.e., paclitaxel; (11)) resistance. Coregulators have emerged as promising targets for ER+ breast cancer as evidenced by recent efforts to develop small molecule inhibitors against PELP1, SRC-3 (12–14) and other coregulators (15–17).

Breast CSCs are a subpopulation of cells found in recurrent breast tumors that are capable of self-renewal and have capacity to repopulate the heterogenous tumor (18). These cells are generally resistant to endocrine therapy and chemotherapy, making them difficult to completely eradicate. Previous work from our lab has demonstrated that PELP1 and SRC-3 form transcriptional and signaling complexes that promote expansion and survival of breast cancer stem-like cells (CSCs) (11,19). Our data also suggests that PELP1/SRC-3 signaling leads to altered transcriptional gene programs that contribute to breast CSC populations. These PELP1/SRC-3 complexes were found to be enriched in tamoxifen and paclitaxel-resistant ER+ breast cancer models (11). Moreover, separate studies have shown that CSC activity is increased in ER+ breast cancer models and patient samples following endocrine therapy (20,21) or chemotherapy (22). Although there have been clinical trials in other solid cancer types that have evaluated the benefit of targeting CSC-associated pathways (23), there are no approved CSC-targeted therapies available.

In this study, we aimed to define the role of PELP1 and SRC-3 in therapy-resistant breast CSC populations using a paclitaxel-resistant ER+ breast cancer cell model. Our findings indicate that paclitaxel resistance elicits a distinct transcriptional response in CSC populations, and correlates with published gene signatures derived from therapy-resistant breast cancer studies. Moreover, our studies reveal insights into the genomic binding patterns of coregulators (PELP1, SRC-3) and associated steroid hormone receptors (ER alpha, PR) in paclitaxel-resistant enriched CSCs. Understanding factors that contribute to therapy-resistant populations such as CSCs will be crucial to developing effective strategies to treat advanced ER+ breast cancer patients.

## MATERIALS AND METHODS

### General Reagents

Estradiol (E2; Sigma) and hydrocortisone (Sigma) stocks were prepared in ethanol (EtOH). BP-1-102 (Selleckchem), C188-9 (Selleckchem), and STAT3-in-1 (Selleckchem) stocks were prepared in DMSO. Epidermal growth factor (EGF; Sigma) was prepared in 0.1% BSA.

### Cell Culture

STR authentication for cell lines was performed by ATCC (October 2019). All cell lines were tested for mycoplasma prior to the initiation of experiments. All experiments were performed within 15 passages after authentication. MCF7 TaxR cells were cultured as described (11) in the presence of 2 μM taxol. MCF7 PELP1 cells were cultured as described (19). For bioluminescent imaging, MCF7 cells were transduced with a luciferase lentivirus vector (pLenti CMV puro LUC; Addgene, w168-1). For experiments with hormone treatment (i.e., E2), cells were hormone-starved in phenol-free modified IMEM (Gibco, #A1048801) containing 5% DCC for 16 hours prior to treatment. For 2D conditions, cells were plated into growth media. For 3D (tumorsphere) conditions, cells were grown in a phenol-red free MEBM (Lonza, #CC3153) containing 0.5% methylcellulose (Sigma), 1% B27 supplement (Gibco), 1% penicillin-streptomycin, 5 μg/ml insulin (Gibco), 20 ng/ml EGF, 1 ng/ml hydrocortisone, and 100 μM β-mercaptoethanol (MP Biomedicals) in ultra-low attachment (ULA) plates (Corning).

### CD44/CD24 Populations (Flow Cytometry)

For CD44/CD24 detection, cells were dissociated with Accutase (Gibco). Cells (5 x 10^5^) were resuspended in FACS buffer (D-PBS containing 2% FBS) with APC-CD44 (1:25; BD Pharmingen) and CD24-PE (1:50; BD Pharmingen) conjugated antibodies and incubated at 4°C for 30 min. Cells were washed with cold FACS buffer, resuspended in cold FACS buffer, and subjected to flow cytometry. Data were plotted as CD24-PE versus CD44-APC to identify CD44^hi^/CD24^lo^ populations based on single stained controls.

### ALDH Activity (Flow Cytometry)

An ALDEFLUOR assay kit (Stem Cell Technologies) was used to measure aldehyde dehydrogenase (ALDH) activity. Cells were dissociated using Accutase and resuspended (5 x 10^5^ cells) in ALDEFLUOR buffer. ALDEFLUOR reagent was added, and then half of the cells were transferred to a control tube containing DEAB. Cells were incubated at 37°C for 45 min, washed cold with FACS buffer, and subjected to flow cytometry. Sorting gates were established using DEAB-treated cells.

### Mammary Intraductal (MIND) Model

Intraductal injections were performed as described (24) in seven-week-old female NOD.Cg-*Prkdc^scid^ Il2rg^tm1Wjl^*/SzJ (NSG) mice (#005557, Jackson Laboratory). Mice were anesthetized with 2% inhaled isoflurane prior to intraductal injections. Five mice/group were injected with 5.0 x 10^4^ cells into the teat of the 4^th^ inguinal glands with the indicated breast cancer cell line. Engrafted mammary glands were harvested 12 weeks after injection, fixed in 4% paraformaldehyde, and processed for hematoxylin and eosin (H&E) staining or immunohistochemistry. For bioluminescent imaging (BLI), mice were injected with 100 μl of 0.1M luciferin in PBS (Revvity) prior to imaging. Tumor cell growth *in situ* was followed weekly after intraductal injection by BLI with an IVIS Spectrum imaging system. All animal studies are compliant with ethical regulations approved by the University of Minnesota IACUC committee.

### Histological Analysis

Tissues were fixed in 4% paraformaldehyde and sectioned for H&E and immunohistochemical (IHC) staining. Mammary glands were stained using antibodies against CK19, (cat # MS-198-P, Thermo Fisher) SMA (cat # E2464, Spring Bioscience), ER alpha (cat # ER-6F11-L-F, Leica Biosystems), and PR (cat # PGR-312-L-F, Leica Biosystems). Full H&E sections were scanned at University Imaging Center and analyzed using QuPath to quantitate the total mammary gland area (%) that contained tumor cells. Two-pixel classifiers were used to identify tissue and tumor regions, respectively. Tumor regions were split into individual areas and measured, excluding areas below 312.5 µm^2^ and filling holes up to 62.5 µm^2^. The total area of the resulting tumor regions was divided by the area of the tissue section times 100 to obtain the percent coverage. Code and QuPath classifiers are available at https://github.com/tp81/ostrander-2020.

### CTC Soft Agar Assays

Fresh mouse blood samples were collected by cardiac puncture and processed using Isolymph/Ficoll-Paque (Sigma). Circulating tumor cells in the buffy coat layer were seeded into DMEM containing 5% FBS, 1X sterile low melt agarose (Thermo Fisher), and 1X penicillin streptomycin. Colonies were grown for 14 days at 37 °C. Data are presented as the average ± SD of five biological replicates.

### Invasive Regions

Tumor invasion was evaluated via immunofluorescence (IF) staining of human-specific CK19 (tumor cells), murine SMA (myoepithelial/stromal boundary), and DAPI (nuclei). Regions exhibiting human tumor cell extension beyond the SMA-positive boundary were categorized as invasive. Conversely, regions where tumor cells were strictly confined within the SMA boundary were designated as non-invasive. For each mammary gland, the percentage of invasion was quantified as: percent invasive regions = (number of invasive regions) / (total number of regions) x 100.

### Bioluminescent Imaging

*In vivo* luciferase expression was performed on an IVIS Spectrum (PerkinElmer) using Living Image software (Caliper LifeSciences) in the University Imaging Center (UIC). Images were taken 1, 8, 30, 60, 90 and 120 days post-intraductal injection using 100 μl of Rediject D-luciferin (Revvity) injected intraperitoneally. Quantitation of photon emittance was also performed with Living Image software. For *ex vivo* BLI, mice were injected with 100 μl Rediject D-luciferin prior to euthanizing the animals by CO_2_ asphyxiation. Organs were then removed and imaged on the IVIS Spectrum (n=4 per condition). For *in vivo* imaging, quantitation of photon emittance was performed with Living Image software.

### RNA-Sequencing

#### Sample preparation and sequencing

For 2D samples, MCF7 parental and MCF7 TaxR cells were plated in triplicate in standard growth media. For 3D samples, cells were plated in triplicate into tumorsphere media in ULA plates and allowed to form for 6 days. RNA extraction was performed using RNeasy Mini Kit (Qiagen). Purity of the total RNA samples was assessed using BioAnalyzer (Agilent) and samples with an RNA integrity score >8 were used for library construction by the University of Minnesota Genomics Core. Libraries were built from individual samples with the TruSeq Stranded mRNA kit (Illumina). 50 base pair paired-end sequencing was performed using Illumina HiSeq 2500 system. On average >12 million reads were sequenced per sample.

#### Data analysis

Quality scores across sequenced reads were assessed using FASTQC. Trimmomatic (25) was used to trim low-quality reads and Illumina adapters. HISAT2 (26) was used to align fastq files to human genome GRCh38. Subread featureCounts (27) was used to calculate raw expression counts. Differential expression analysis was performed using DESeq2 (28). Genes with a Benjamini-Hochberg corrected q-value of ≤ 0.05 and log2 fold change greater than 1 or less than -1 were considered differentially expressed. Comparative gene set enrichment analysis (GSEA) was performed using the ClusterProfiler package (29) to identify differentially enriched pathways between comparisons. Kaplan-Meier plot for LIMCH1 was created using R package survival with two groups as below median and above median fold change in TCGA luminal (A or B) tumors. TCGA luminal tumors log 2-fold change expression heatmap was annotated with difference in median survival days and -log10(chisquare p-value) using Bioconductor package ComplexHeatmap (30).

### ATAC-seq

#### Sample preparation and sequencing

Nuclei of MCF7 parental and MCF7 TaxR cells (3D conditions) were isolated using a hypotonic lysis buffer and treated with Tn5 enzyme (Nextera DNA Sample Preparation Kit; Illumina, #FC-121-1031) to generate ATAC-seq libraries. Two biological replicates were prepared for each experimental condition. Libraries were barcoded and amplified following established protocols (31), pooled, then sequenced on an Illumina NextSeq500 platform (76 bp single-end mode).

#### Data analysis

see CUT&RUN analysis section.

### CUT&RUN

#### Sample preparation and sequencing

CUT&RUN (32) was performed using MCF7 parental and MCF7 TaxR cells. Cells were plated in triplicate into tumorsphere media in ULA plates and allowed to form for 6 days. Due to the low cell input yielded from 3D cultures, we utilized CUT&RUN as the approach to define specific transcription factor (TF) occupancy in MCF7 TaxR compared to MCF7 parental cells. For each condition, 2 biological replicates (each replicate consisted of 3 wells of a 6-well plate per culturing repeat) were pooled together for library preparation. Per library sequencing depth and FRiP is provided in **Supplementary Table 1** for quality control. For CUT&RUN, we utilized antibodies specific for ER alpha (MC-20; Santa Cruz, #sc-542), PR (D8Q2J; Cell Signaling, #8757), SRC-3 (5E11; Cell Signaling, #2126) PELP1 (Bethyl Labs, #A300-180), and normal rabbit IgG (IgG control, Millipore #12-370). CUT&RUN libraries were amplified and barcoded using Clontech DNA Smart ChIP-Seq kit (Clontech, #634866) per manufacturer’s instructions, then pooled for sequencing on an Illumina NextSeq500, 76bp paired-end run.

#### Data analysis

Reads from each replicate were mapped to the indexed GRCh38 genome using Bowtie2 (33) short-read aligner tool with very-sensitive setting, suppressing unpaired and discordant alignments, and only considering a minimum of 10 bp and a maximum of 700 bp fragment length. Duplicates were removed from bam files with Picard MarkDuplicates with default parameters. MACS2 (34) was then used to call peaks using the Bowtie2-generated bam files, using a tag size of 25 bp and a p-value cutoff of 1e-3. During peak calling for CUT&RUN datasets, each sample’s signal was normalized against background signal using the IgG control (specifying -c option in MACS2 callpeak command). Overlap between the called peaks for selected samples were assessed using Intervene (venn, --save-overlaps) (35). Any base pair overlap was enough to consider two regions “shared” and regions where no overlap existed defined the regions as exclusively being in one condition. For ATAC-seq datasets, only peaks shared across 2/2 replicates were used in downstream analysis.

For visualization in the UCSC Genome Browser (36), bigWig tracks for each dataset were generated by applying the bamCoverage function of deepTools (37) using RPGC normalization. Peaks in bed files were annotated for gene association using HOMER (38) with standard GRCh38 genome reference (annotatePeaks). Annotations for called peaks were grouped into intergenic, promoter and genic (containing 5’UTR, exons, introns, transcription termination sites, 3’UTR, ncRNA, miRNA, snoRNA, and rRNA) regions for overall characterization of the MACS2 called peaks. GREAT (39) was used for pathway enrichment analysis for the called peaks, using “basal plus extension” parameter (proximal regions were considered to fall within 5kb upstream and 1kb downstream of the transcription start site (TSS) and distal was considered up to 1000kb from TSS). ChromHMM (40,41) analysis was run individually for MCF7 parental and MCF7-TaxR CUT&RUN datasets. BinarizeBed was run with default parameters, followed by LearnModel using 10 states and standard GRCh38 genome reference. To quantify the binding of transcription factors to *ESR1* and *PGR* motifs across conditions, we used the MEME Suite FIMO (42) package. MEME formatted motif files were obtained from the JASPAR CORE 2024 motif database. Background files were created with the MEME Suite fasta-get-markov function (-m 1) and supplied to FIMO (--bfile).

### Reverse-Phase Protein Array (RPPA)

Samples were generated in triplicate. Cells were lysed with RPPA lysis buffer (1% Triton X-100, 50 mM HEPES [pH 7.4], 150 mM NaCl, 1.5 mM MgCl_2_, 1 mM EGTA, 100 mM NaF, 10 mM Na pyrophosphate, 1 mM Na_3_VO_4_, 10% glycerol, freshly added protease and phosphatase inhibitors (Roche #05056489001 and 04906837001, respectively). After clearing by centrifugation, 1.5 μg/ml of sample lysates were denatured in sample buffer (40% Glycerol, 8% SDS, 0.25M Tris-HCl [pH 6.8], beta-mercaptoethanol at 1/10 volume). RPPA was performed by the MD Anderson RPPA Core.

### Intracellular Phospho Staining (Flow Cytometry)

Cells were seeded at 1 x 10^6^ cells in 2D (adherent) or 3D (tumorsphere) conditions. 2D and 3D samples were collected, dissociated with Accutase and washed with 1X PBS containing 1% FBS. The cells were fixed with 2% paraformaldehyde at room temperature for 10 min and permeabilized with 100% cold MeOH for 30 min on ice. Cells were stained with phospho-Ser294 PR antibody (1:50) for 60 min at RT, followed by Alexa Fluor 594-conjugated secondary antibody (1:100, goat anti-rabbit IgG; Invitrogen) for 30 min at RT. The samples were quantified by flow cytometry, and sorting gates were established using unstained control cells.

### Mass Cytometry (CyTOF)

CyTOF experiments were performed as described previously (43). MCF7 parental and MCF7 TaxR cells were plated into tumorsphere media in ULA plates and allowed to form for 6 days. Cells were dissociated using Accutase into single-cell suspension. Prior to incubation with metal-conjugated antibodies, cells were washed once in PBS and re-suspended at a concentration of 1 x 10^7^ cells per ml. Cells were labeled with cisplatin, a dead-cell exclusion reagent for mass cytometry (Fluidigm), blocked with human Fc block (anti-CD16/CD32 antibody, BD Pharmingen), incubated with metal-tagged antibodies to cell surface markers, fixed in 1.6% paraformaldehyde, and permeabilized in 95% ice-cold methanol. Permeabilized cells were labeled with antibodies to intracellular proteins and intercalated with Cell-ID Intercalator-Ir-125 μM (to distinguish single cells). Samples were analyzed with CyTOF2 (Fluidigm). Data analysis, including viSNE, was performed using Cytobank (http://www.cytobank.org/index.html).

### Cell Lysate Preparation

Cells were harvested in RIPA-lite lysis buffer [150 mM NaCl, 6 mM Na_2_HPO_4_, 4 mM NaH_2_PO_4_, 1 mM EDTA, 1 mM NaF, 1% Triton-X 100, supplemented with 1X complete mini protease inhibitors (Roche), 1X PhosSTOP (Roche), 1 mM PMSF, 1 mM NaF, 0.5 mM Na_3_VO_4_, 10 mM beta glycerophosphate (BGP), and 20 µg/ml aprotinin].

### Immunoblotting

Antibodies used: phospho-PR (Ser294 [custom], Pierce), PR (D8Q2J, Cell Signaling), ER alpha (F-10, Santa Cruz Biotechnology), GAPDH (0411, Santa Cruz Biotechnology), goat anti-rabbit IgG-HRP (BioRad), and goat anti-mouse IgG-HRP (BioRad). Blots were developed with ECL using Super Signal West Pico Plus Chemiluminescence Substrate (Pierce) and imaged by film.

### siRNA Transfection

siRNAs were reverse transfected using RNAiMAX (Thermo Fisher) per manufacturer’s instructions. All siRNAs are ON-TARGETplus SMARTpool siRNA (Dharmacon, Horizon Discovery); non-targeting control siRNA pool (D-001810-10-05), human *PGR* (L-003433-00-0005), and human *STAT3* (L-003544-00-0005). Each SMARTpool contains four siRNAs.

### Tumorsphere Assays

Single-cell suspension was filtered through a 40-µm sieve (BD Falcon) and seeded in ULA 24-well plates (1500 cells per well). Cells were grown in supplemented MEBM. For secondary tumorspheres, primary tumorspheres were dissociated using 0.25% trypsin-EDTA. Cells were plated as described above in supplemented MEBM. Tumorspheres were allowed to form for 7-10 days. Tumorspheres were analyzed by total number and scored by manual counting using a scaled grid. Data are presented as the average ± SD of three independent measurements.

### Statistical Analysis

Data were tested for normal distribution using Shapiro-Wilks normality test and homogeneity of variances using Bartlett’s Test. Once data met these two requirements, statistical analyses were performed using one-way or two-way ANOVA in conjunction with Tukey multiple comparison test for means between more than two groups or Student *t* test for means between two groups, where significance was determined with 95% confidence.

## RESULTS

### In vitro and in vivo characteristics of the paclitaxel-resistant MCF7 model

Our prior work showed that MCF7 paclitaxel resistant (TaxR) cells exhibited increased breast CSCs in 3D tumorsphere assays, a readout for cancer stem cell activity and self-renewal (11). To further characterize this finding, we measured known breast CSC markers such as CD44^hi^/CD24^lo^ ratios (**Fig. 1A**) and aldehyde dehydrogenase (ALDH) activity (**Fig. 1B**) by flow cytometry. MCF7 parental and TaxR cells were cultured in 2D adherent or 3D tumorsphere conditions, the latter of which enables expansion of CSCs *in vitro*. CD44^hi^/CD24^lo^ ratios in MCF7 TaxR cells (14.5% ± 1.1) were significantly increased in 2D conditions compared to MCF7 parental (9.8% ± 1.0). This trend was further enhanced in 3D conditions (MCF7 TaxR = 25.2% ± 2.5 to MCF7 parental = 13.7 ± 3.4, p < 0.0001) (**Fig. 1A**). MCF7 TaxR cells had no significant changes in ALDH activity (6.6% ± 7.6) when compared to MCF7 parental (1.5 ± 0.9) in 2D conditions; however, ALDH activity was significantly increased in MCF7 TaxR cells (43.2 ± 14.7) compared to MCF7 parental (5.1 ± 2.5, p < 0.0002) in 3D conditions (**Fig. 1B, 1C**). Together, these results indicate that both 3D culture conditions and paclitaxel resistance increase CSC expansion in MCF7 TaxR cell models.

**Figure 1.**
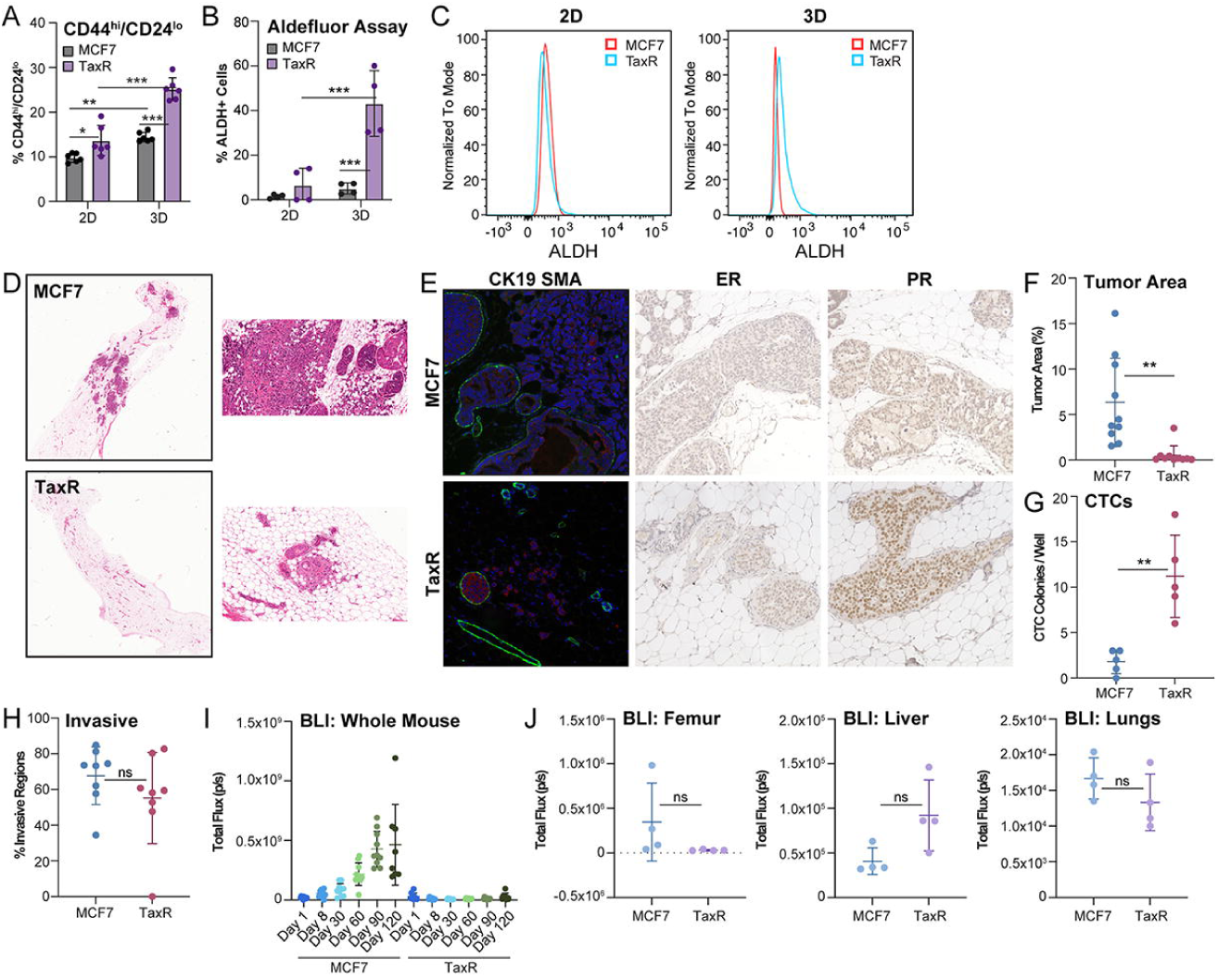
*In vitro* and *in vivo* characteristics of the MCF7 TaxR model. (**A**) Quantification of CD44^hi^/CD24^lo^ populations in MCF7 TaxR cells. (**B**) Quantification and (**C**) histograms of ALDH+ populations in MCF7 TaxR cells. (**D**) Representative H&E stains from MIND glands (MCF7 parental and TaxR). (**E**) Immunohistochemical staining of CK19, SMA, ER, and PR from MIND glands (MCF7 parental and TaxR). (**F**) Tumor area (%) calculated from H&E sections from (**D**). (**G**) Average number of CTC colonies per well from blood samples collected from mice injected with MCF7 parental and TaxR cells. (**H**) Invasive regions (%) calculated from H&E sections from (**D**). (**I**) Quantification of MCF parental and TaxR *in vivo* tumor growth (1-120 days) with bioluminescent imaging plotted as total proton flux (p/s). (**J**) Ex vivo bioluminescence from different organs (femurs, liver, lungs) from MIND xenografts (MCF7 parental and TaxR) plotted as total proton flux (p/s). Graphed data represent the mean ± SD. * p < 0.05, ** p < 0.01, *** p < 0.001.

To examine the *in vivo* effect of paclitaxel resistance, we utilized the mammary intraductal (MIND) tumor xenograft model whereby cells are injected into the mammary ductal structure through the nipple (24,44). MCF7 parental and TaxR cells were injected into the inguinal mammary glands of adult female mice (7 weeks old, 5 mice/group) to generate MIND tumors. Mice were sacrificed at 12-weeks post injection, and H&E (representative figures shown; **Fig. 1D**) and immunohistochemistry (IHC) staining for CK19, SMA, ER, and PR (**Fig. 1E**) were performed on MIND tissue. H&E staining revealed areas of significant tumor growth in the mammary glands of mice injected with MCF7 parental cells, while smaller areas were observed in mice injected with TaxR cells. A human specific CK19 antibody was used to identify MCF7 parental and TaxR cells within the mammary gland, and SMA staining was used to outline mammary gland ducts to determine if injected cells are contained within the duct or have invaded into the mammary fat pad. IHC staining demonstrated that ER levels between MCF7 parental and TaxR were comparable, whereas PR levels were noticeably higher in MCF7 TaxR MIND xenografts. Tumor area was calculated from H&E images and revealed increased tumor volumes in MCF7 parental (6.3% ± 4.9) compared to TaxR (0.5% ± 1.1, p = 0.0059) (**Fig. 1F**). We also collected blood samples at time of animal euthanasia, to evaluate the presence of disseminated circulating tumor cells (CTCs), which are a marker of stem-like behavior and metastatic potential (45). We observed that mice injected with MCF7 TaxR cells exhibited a significantly higher number of CTC colonies (11.2 ± 4.6) than MCF7 parental (1.8 ± 1.3, p = 0.0022) in soft agar assays (**Fig. 1G**). Invasive regions calculated from H&E and CK19/SMA images did not exhibit any detectable trends between groups (**Fig. 1H**). *In vivo* real-time bioluminescence (BLI) imaging in a separate cohort showed that mice injected with luciferase-labeled MCF7 parental cells showed significant tumor growth by 60 days, increasing over the course of 120 days. In contrast, MCF7 TaxR did not exhibit measurable changes in whole body imaging (**Fig. 1I**). *Ex vivo* BLI signal was measured for excised femurs, liver, and lungs from MCF7 parental and TaxR xenografts. Quantification showed no trends for signals obtained from the femur or lungs, and an increased signal in liver metastases in MCF7 TaxR xenografts; this was not found to be statistically significant (**Fig. 1J**). Our results show MCF7 TaxR cells are enriched for CSC marker-positive populations *in vitro* and dissociate primary tumor growth from dissemination *in vivo*.

### Paclitaxel resistance induces differential transcriptional programs in 3D culture

To determine how CSC populations regulate distinct gene programs in the context of paclitaxel resistance, we performed RNA-seq studies in MCF7 parental and TaxR cell models grown in 2D adherent or 3D tumorsphere conditions. Principal component analysis (PCA) of transcriptional profiles separated MCF7 parental and MCF7 TaxR cells (48.6% of variance) and further distinguished samples grown under 2D and 3D culture conditions (32.8% of variance), suggesting that MCF7 parental and TaxR cells have distinct transcriptional profiles and that 3D culture conditions amplify resistance-associated differences (**Fig. 2A**). Analysis across 2D and 3D conditions identified differentially regulated genes (DEGs) unique to MCF7 parental (358 upregulated, 284 downregulated) and TaxR (758 upregulated, 560 downregulated) cells (**Fig. 2B**). Pathway analysis of the top upregulated genes in 3D MCF7 TaxR samples revealed activation of pathways involved in the interferon immune response, epithelial-mesenchymal transition, and STAT signaling, while pathways associated with cell cycle regulation were downregulated (**Fig. 2C, Supplementary Table 2**). Similar analyses were performed for the MCF7 TaxR 2D versus 3D and MCF7 parental 2D versus 3D comparisons. Of note, we observed activation of interferon signaling in 3D MCF7 TaxR (**Supplementary Fig. 1A**) comparisons, but not 3D MCF7 parental (**Supplementary Fig. 1B**).

**Figure 2.**
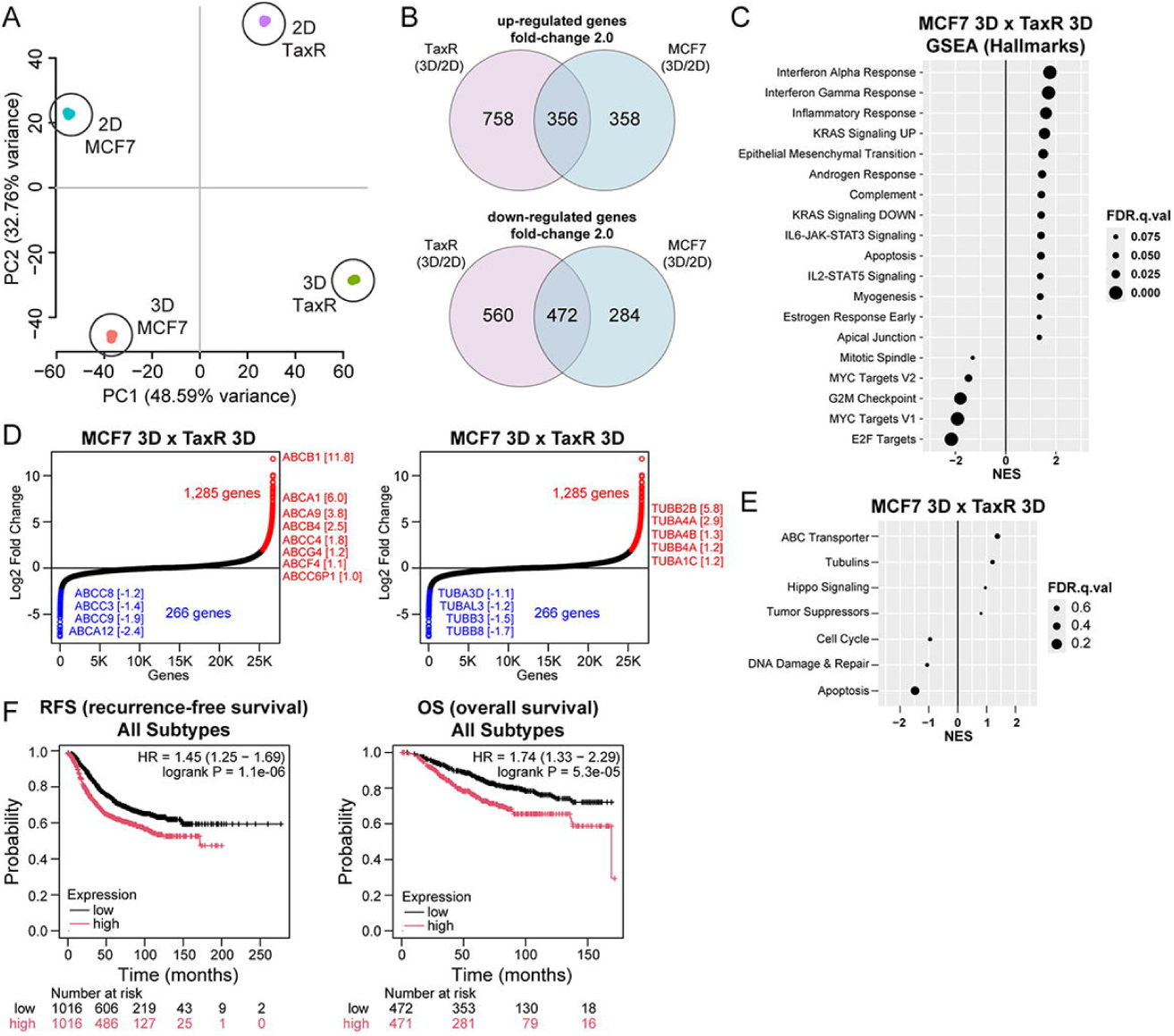
Taxol resistance-induced gene expression is altered in 3D conditions. (**A**) PCA plot showing distribution of 2D and 3D sample groups from RNA-seq performed in MCF7 TaxR cells. (**B**) Venn diagrams showing differentially expressed genes up or downregulated >2-fold in MCF7 TaxR cells (2D versus 3D). (**C**) GSEA (Hallmarks) dot plot showing differentially regulated pathways in 3D comparison of MCF7 versus MCF7 TaxR. (**D**) S-plot showing ABC transporter (*left*) and tubulin (*right*) gene expression in 3D comparison of MCF7 versus MCF7 TaxR. (**E**) GSEA dot plot showing expression of published gene signatures (46,48,50–52) in 3D comparison for MCF7 versus MCF7 TaxR. (**F**) Recurrence-free survival (RFS) (*left*) and overall survival (OS) (*right*) of published gene signatures (46,48,50–52) in all breast cancer subtypes using the Kaplan-Meier plotter breast cancer database for genes with >1 log2 fold change (53).

Further analysis of DEGs revealed significantly higher expression of several ATP-binding cassette (ABC) transporters (**Fig. 2D**, *left*) and tubulin family members (**Fig. 2D**, *right*) in 3D MCF7 TaxR compared to MCF7 parental cells, which is consistent with their reported upregulation in paclitaxel resistance (46–48). Of note, this includes ABCB1, which encodes the drug efflux transporter P-glycoprotein and is also known as multidrug resistance protein 1 (MDR1). Analysis of established gene signatures associated with paclitaxel resistance (ABC transporters, 47 genes (46); tubulins, 17 genes (48); Hippo pathway, 37 genes (49,50); tumor suppressor gene, 21 genes (51); and ER+ breast cancer specific studies [i.e., cell cycle, DNA damage & repair, and apoptosis; 3 gene signatures, ∼30 genes each] (52) (**Supplementary Table 3**)) identified ABC transporters and tubulins among the top 20 most highly expressed genes in 3D MCF7 TaxR cells (**Supplementary Table 3**). However, analysis of the complete gene set did not reach statistical significance (**Fig. 2E**), suggesting that 3D cultured MCF7 TaxR cells exhibit a subset of previously reported paclitaxel-resistance associated transcriptional features. Using the Kaplan-Meier plotter breast cancer database (53), Higher expression of the top 20 genes exhibiting >1 log2 fold change (**Supplementary Table 3**) was associated with shorter recurrence-free survival (RFS) (**Fig. 2F**, *left*) and overall survival (OS) (**Fig. 2F**, *right*) in all subtypes of breast cancer. Together, these results show that MCF7 TaxR cell models are enriched for distinct CSC populations with transcriptional features associated with paclitaxel resistance and poor breast cancer outcomes.

### Cancer stem-like signatures link endocrine resistance with chemotherapy-resistant models

Endocrine targeting therapies are a clinical mainstay for treating ER+ breast cancer patients, whereas chemotherapies such as paclitaxel are used in the neoadjuvant setting or after disease progression post targeted approaches (i.e., aromatase, CDK4/6 or PI3K/AKT/mTOR pathway inhibitors). We next examined whether MCF7 TaxR cells share transcriptional features with breast cancer tumors resistant to endocrine therapy (54,55). This analysis revealed an inverse correlation between transcriptional programs associated with endocrine therapy resistance in patients and those observed in 3D MCF7 TaxR cells (**Fig. 3A**), suggesting that endocrine targeting therapy resistance and paclitaxel resistance drive distinct gene expression signatures in breast cancer cells.

**Figure 3.**
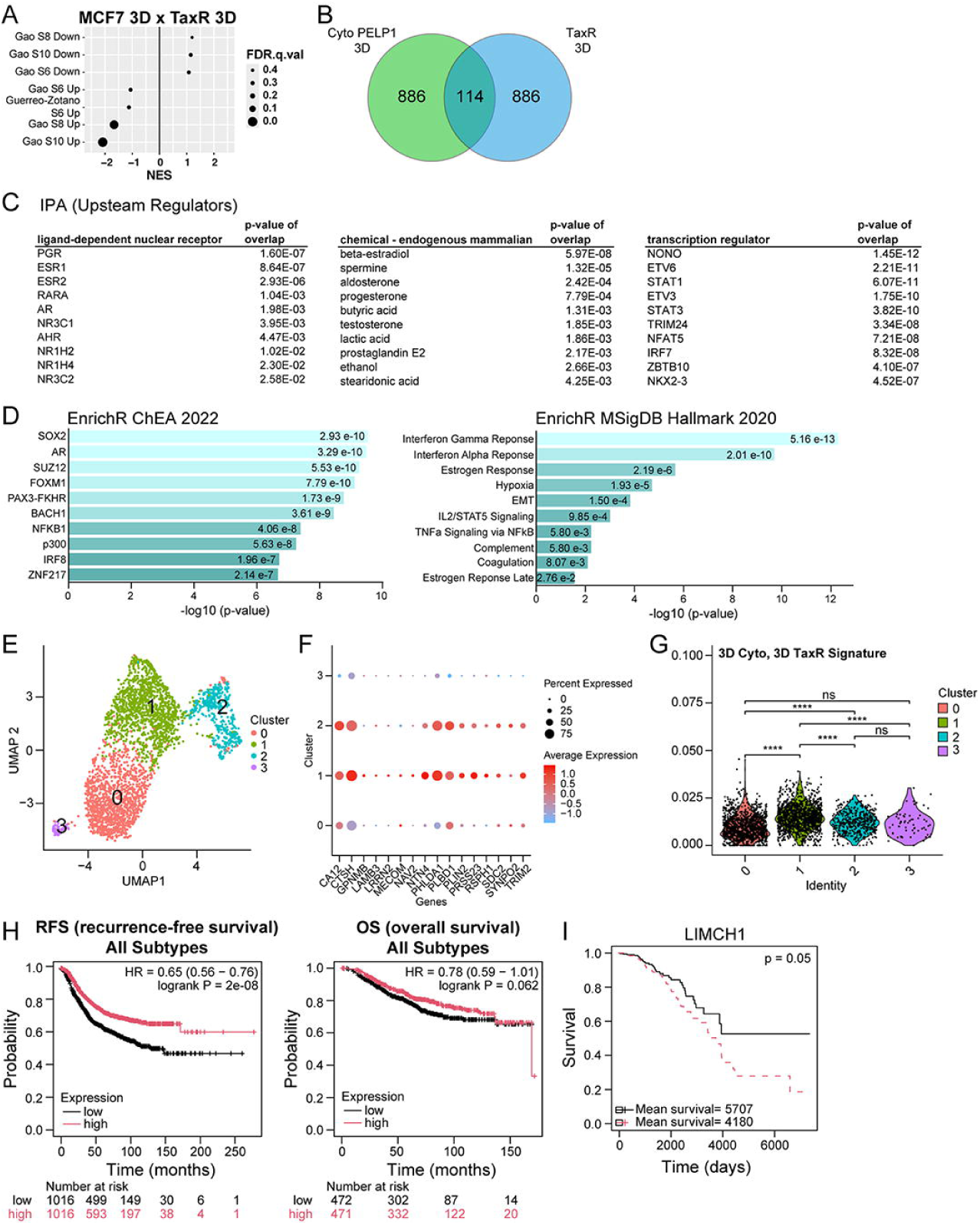
Association of MCF7 TaxR gene signatures with published endocrine-resistant models. (**A**) GSEA dot plot showing expression of published gene signatures derived from endocrine therapy-resistant datasets (54,55) in 3D MCF7 TaxR. (**B**) Venn diagram showing unique genes upregulated >1 log2 fold change in 3D comparison for MCF7 Cyto PELP1 and MCF7 TaxR cells. (**C**) Ingenuity Pathway Analysis (IPA) of 114 overlapping genes from 3D MCF7 Cyto PELP1 versus 3D MCF7 TaxR. (**D**) EnrichR analysis of 114 overlapping genes from 3D MCF7 Cyto PELP1 versus 3D MCF7 TaxR. (**E**) Mapping of 114 overlapping genes onto UMAP from single-cell transcriptomes derived from endocrine-resistant models (59). (**F**) Bubble plot showing expression of top genes from 114 overlapping gene list in Clusters 0-3 from (59). (**G**) Violin plots showing expression of 114 genes onto Clusters 0-3 from (59). (**H**) RFS (*left*) and OS (*right*) of 114 overlapping genes in all breast cancer subtypes using the Kaplan-Meier plotter breast cancer database. (**I**) Survival curve of LIMCH1 using luminal breast cancer subtypes from TGCA database (lower median fold change = black, upper median fold change = red).

In prior work, we have shown MCF7 Cyto PELP1 cells confer enhanced tamoxifen (10) and paclitaxel resistance (11) compared to nuclear (wild-type, WT) PELP1 cells. This model was engineered by our lab to slow the rate of nuclear translocation and increase steady-state levels of PELP1 in the cytoplasm (19). Therefore, we utilized our prior gene expression studies by taking unique genes upregulated >1 log2 fold change in 3D cultured MCF7 Cyto PELP1 (11) and MCF7 TaxR cells and identified 114 overlapping genes from this comparison (**Fig. 3B, Supplementary Table 4**). We performed Ingenuity Pathway Analysis (IPA) of upstream regulators on these 114 shared genes. Notably, this analysis revealed upregulation of nuclear receptors (NR) (e.g., PR, ER, AR), endogenous mammalian chemicals (e.g., steroid hormones), and transcription regulators associated with nuclear receptor action (e.g., STATs) (**Fig. 3C, Supplementary Table 5**). This overlapping gene set was further explored using EnrichR, a comprehensive gene set enrichment analysis tool (56,57). Results from our EnrichR analyses using the ChEA 2022 and MSigDB Hallmark 2020 datasets corroborated our IPA results (**Fig. 3D**), and revealed enrichment of Sox2, a well-characterized factor involved in embryonic development and CSC maintenance (58).

We then utilized a single-cell RNA-seq dataset generated from endocrine-resistant ER+ breast cancer cells containing stem-like cell populations to see if our 114 shared gene list (**Supplementary Table 4**) correlated to these published studies (59) (**Fig. 3E**). In Semina et al., Clusters 1 and 2 were found to be associated with CSC populations (59). Genes from our 114 shared gene list were plotted individually (**Fig. 3F***, top 16 genes*) and as a signature (**Fig. 3G**). These analyses revealed that at least 16 genesfrom our 114 shared gene list were associated with the cancer stem-like Clusters 1 and 2 from (59). Analysis performed with Kaplan-Meier plotter revealed that expression of the top 100 shared genes was significantly associated with increased RFS, but not OS, in all subtypes of breast cancer (**Fig. 3H**). Similar trends were observed with respect to RFS and OS when evaluated in the ER+ only patient cohort (**Supplementary Fig. 2A**). We assessed RNA expression of our 114 shared gene list using all breast cancer subtypes from the TCGA database; genes showing the most significant trends in expression are labeled (**Supplementary Fig. 2B**). Out of these, *LIMCH1,* a gene involved in cell motility, stress fibers, and focal adhesions, was the only gene associated with decreased OS in the TCGA cohort (**Fig. 3I**). Overall, these analyses demonstrate that genes identified from our CSC-enriched gene expression studies (**Supplementary Table 4**) in MCF7 TaxR and MCF7 Cyto PELP1 models are also identified in published studies derived from endocrine-resistant models.

### Paclitaxel resistant phenotypes associate with specific chromatin accessibility and transcriptional regulator occupancy

Our RNA-seq analyses revealed changes to the transcriptional state of MCF7 TaxR cells, prompting us to investigate whether these differences were driven by alterations in genome-wide chromatin accessibility and/or transcriptional regulator occupancy. We performed ATAC-seq on MCF7 parental and TaxR cells cultured in 3D tumorsphere conditions to assess genome-wide chromatin accessibility. Of the 23,641 peaks called in MCF7 parental cells and 33,882 peaks called in MCF7 TaxR cells, 17,142 were shared between the 2 populations, indicating substantial conservation of chromatin accessibility in the resistant cells (**Fig. 4A**). 6,499 and 16,740 peaks were unique to MCF7 parental and TaxR cells, respectively (**Fig. 4A**). Genomic annotation showed that a smaller proportion of MCF7 TaxR peaks mapped to promoter regions compared with MCF7 parental peaks (27.3% versus 33.8%), while a larger proportion mapped to intergenic regions (35.9% vs. 30.7%) (**Fig. 4B**). We performed CistromeDB analysis on the unique peaks from each cell line to identify potential transcription factor regulatory regions. We found that MCF7 parental cells were defined by unique open chromatin regions, which were enriched for DNA motifs recognized by hormone-receptor pathway factors, particularly ER (**Fig. 4C**). In MCF7 TaxR cells, the DNA motif landscape at accessible chromatin regions were biased toward AP-1 transcriptional machinery (FOS/FOSL2) and chemotherapy resistance-associated regulators like FOXM1 (**Fig. 4D**).

**Figure 4.**
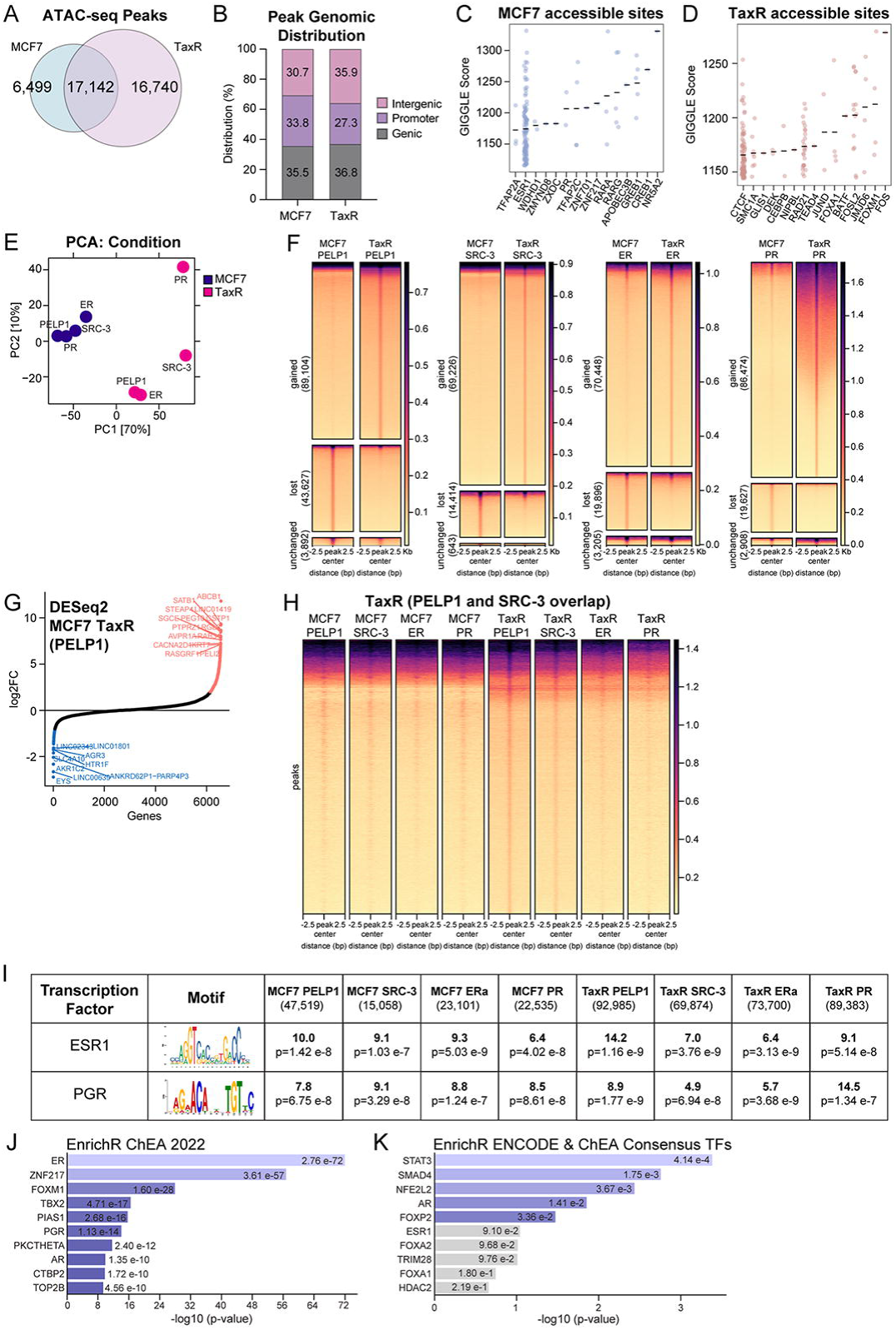
Paclitaxel resistance reprograms chromatin accessibility, coregulator and transcription factor co-occupancy. (**A**) Venn diagram illustrating unique and shared peaks from ATAC-seq performed in MCF7 TaxR models. (**B**) Peak genomic distribution from ATAC-seq performed in MCF7 TaxR models. GIGGLE plots of accessible sites from (**C**) MCF7 parental and (**D**) TaxR models. (**E**) PCA plot showing distribution of MCF7 TaxR CUT&RUN by condition (PELP1, SRC-3, ER, PR). (**F**) Density plots showing PELP1, SRC-3, ER, and PR peaks that are gained and lost in MCF7 TaxR binding sites. (**G**) Gene expression linked to PELP1 binding sites. Genes are ranked by log2 fold change expression in MCF7 TaxR cells. (**H**) Density plots showing overlap for PELP1 and SRC-3 peaks in MCF7 TaxR binding sites. (**I**) Motif analysis of ER and PR for overlapping transcription factors in MCF7 (parental and TaxR) peaks. (**J**) EnrichR ChEA analysis of PELP1/SRC-3 overlapped peaks. (**K**) EnrichR ENCODE & ChEA Consensus TFs analysis of PELP1/SRC-3 overlapped peaks.

Given accumulating evidence that paclitaxel resistance is associated with altered steroid hormone receptor signaling and coregulator function, particularly in breast and prostate cancers (60,61), we initially focused on defining how paclitaxel resistance state reshapes chromatin occupancy of core transcriptional regulators in ER+ breast cancer. Specifically, we interrogated the genomic localization of steroid hormone receptors ER and PR, together with associated coregulators PELP1 and SRC-3, to determine how their chromatin binding is reprogrammed during acquisition of taxane resistance. We utilized CUT&RUN to define specific transcription factor (TF) occupancy in MCF7 TaxR cells compared to MCF7 parental cells. PCA plots of CUT&RUN called peaks revealed a bimodal distribution of TF occupancy, with robust separation of samples according to paclitaxel sensitivity (MCF7 parental, *blue*) versus resistance (MCF7 TaxR, *pink*) along the first principal component (PC1, 70% variance explained) (**Fig. 4E**). Notably, a secondary separation was observed along PC2 (10% variance explained), in which CUT&RUN profiles for ER, PELP1, and SRC-3 from MCF7 TaxR cells clustered distinctly from their MCF7 parental counterparts (**Fig. 4E**). Consistent with the PCA results, density plot analyses of CUT&RUN signal intensity across genomic regions revealed a bimodal distribution of TF binding events between MCF7 parental and TaxR cells. For each profiled factor (i.e., PELP1, SRC-3, ER, or PR), most peaks exhibited condition-specific enrichment, with only a small fraction of binding sites shared between paclitaxel-sensitive and -resistant states (**Fig. 4F**). These findings suggest that paclitaxel resistance is associated with widespread redistribution of TF occupancy rather than uniform changes in binding strength.

PELP1 functions as a core nuclear receptor scaffolding protein that integrates ER and PR signaling with chromatin-modifying enzymes and transcriptional co-activators, including SRC-3 (19,62). Unlike ER or PR, whose genomic occupancy is strongly influenced by ligand availability and receptor expression levels, PELP1 operates as a context-dependent chromatin adaptor, making it particularly sensitive to cellular state transitions such as therapy-induced stress and acquisition of drug resistance (6). In fact, our prior studies have found increased PELP1/SRC-3 nuclear interaction in MCF7 TaxR cells, and that disrupting this interaction inhibited CSC activity (11). Therefore, given the reprogramming of TF occupancy observed in MCF7 TaxR cells, we next focused on defining how changes in PELP1 genomic binding relate to altered gene expression. To this end, we assigned each PELP1 CUT&RUN peak called in MCF7 TaxR cells to its nearest gene and integrated these data with RNA-seq results from **Fig. 2** by ranking associated genes according to their log2 fold-change in expression between 3D MCF7 parental and TaxR cells. This integrative analysis revealed that most genes associated with PELP1 CUT&RUN peaks in MCF7 TaxR cells (n = 6,564 in total) were transcriptionally upregulated in the resistant state. Specifically, n = 414 genes linked to PELP1 occupancy exhibited a log2 fold change >2 in MCF7 TaxR cells, whereas a smaller subset (n = 63) of PELP1-associated genes were downregulated at the mRNA level (**Fig. 4G**). These findings suggest that PELP1 occupancy redistribution in paclitaxel-resistant cells is associated with transcriptional activation rather than repression, supporting a role for PELP1 in pro-treatment resistance gene expression programs. Notably, this analysis revealed enrichment of ABC transporter genes, including *ABCB1*, which is a well-established mediator of chemoresistance, as linked with PELP1-associated occupancy and gene upregulation in TaxR cells (**Fig. 4G, Supplementary 3A**). Given our prior observation that PELP1 and SRC-3 nuclear interactions are increased in MCF7 TaxR cells (11), we next examined whether these coregulators exhibit increased genomic co-occupancy in the TaxR cells. Overlapping peak analyses revealed a marked enrichment of shared PELP1/SRC-3 binding sites in MCF7 TaxR (**Fig. 4H**, 3741 overlapping peaks) compared to MCF7 parental cells (**Supplementary Fig. 3B,** 1261 overlapping peaks), supporting the formation of a coregulatory network in paclitaxel-resistant CSC-enriched populations.

Given that neither PELP1 or SRC-3 directly bind DNA, but rather associate with histones or DNA-bound TFs, we next decided to search for specific DNA binding motifs (ER and PR) enriched in their respective CUT&RUN profiles with FIMO (**Fig. 4I)**). Within the PELP1 and SRC-3 CUT&RUN analysis we observed an enrichment in ER and PR motifs for the MCF7 TaxR CUT&RUN peaks compared to MCF7 parental cells (ER: 14.2% vs 10%; PR: 8.9% vs 7.8%), but a loss of these binding sites within the SRC-3 CUT&RUN peaks (ER: 7% vs. 9.1%; PR: 4.9% vs. 9.1%). In addition, we found an enrichment of PR motifs within the PR CUT&RUN peaks in MCF7 TaxR cells, 14.5% of peaks compared to 8.5% of peaks in MCF7 parental cells. ER motif enrichment within the ER CUT&RUN, 6.4% of peaks in MCF7 TaxR cells, was less pronounced relative to MCF7 parental (9.3% of peaks, **Fig. 4I**). Consistent with this model, EnrichR analysis of PELP1/SRC-3 overlapping peaks revealed significant enrichment for ER and PR binding signatures (ChEA 2022; **Fig. 4J**), as well as downstream PR-associated signaling effectors such as STAT3 (ENCODE & ChEA Consensus TFs; **Fig. 4K**), implicating steroid hormone receptor–driven inflammatory and survival pathways in CSC maintenance.

To characterize combinatorial patterns of transcription factor and coregulator occupancy, we applied ChromHMM (40) to the CUT&RUN datasets and compared the resulting occupancy-defined chromatin states between MCF7 parental and MCF7 TaxR cells. This analysis revealed chromatin states that were associated with paclitaxel sensitive and resistant conditions. We found that in MCF7 parental cells, chromatin State 8 was annotated as the predominant active transcription start site (TSS) state with comparable levels of CUT&RUN peaks observed in all profiled TFs (**Fig. 5A**), whereas in MCF7 TaxR cells, chromatin States 5 and 9 represented dominant active TSS-associated configurations, with strong PELP1 association (**Fig. 5B**). EnrichR gene analyses of active states using ChEA 2022 (**Fig. 5C, 5D**) and MSigDB Hallmark datasets (**Supplementary Fig. 4A, 4B, 4C**) indicated that TaxR chromatin State 9 was significantly enriched for ER and PR signaling pathways (**Fig. 5D, Supplementary Fig. 4B**), further supporting a steroid hormone receptor–driven reprogramming of transcriptional control in resistant cells.

**Figure 5.**
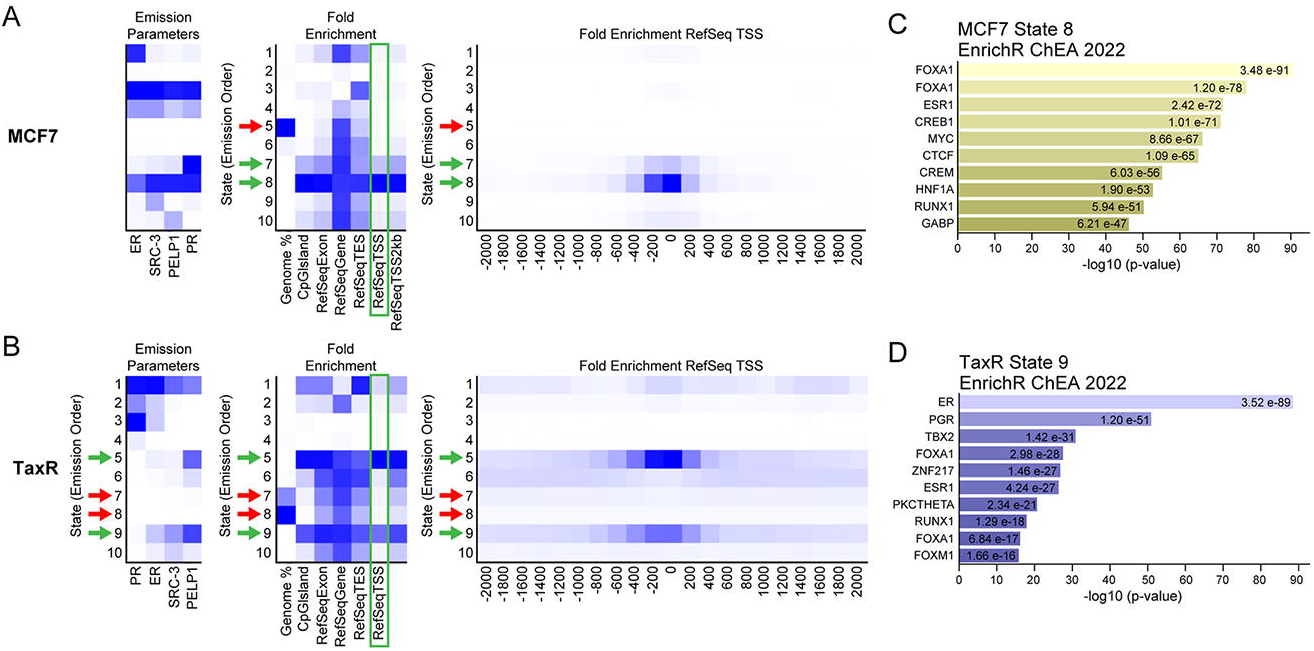
Distinct transcription factor/coregulator states in MCF7 TaxR models. ChromHMM analysis for (**A**) MCF7 and (**B**) MCF7 TaxR. EnrichR ChEA analysis of ChromHMM (**C**) MCF7 State 8 and (**D**) MCF7 TaxR State 9. Green arrows indicate states associated with TSS, red arrows indicate states not associated with TSS.

Building on our previous work demonstrating that cytoplasmic localization of PELP1 is sufficient to induce CSC–associated transcriptional programs (11), we next sought to determine whether paclitaxel-resistant cells adopt chromatin states similar to those driven by aberrant PELP1 localization. To address this, we compared ChromHMM-defined transcription factor/coregulator chromatin states between MCF7 TaxR cells and our previously published engineered PELP1 localization models (19). We found that TaxR cells shared a greater number of active transcriptional states with cytoplasmic PELP1-expressing cells (n=4) than with nuclear (wild-type) PELP1 cells (n=2; **Supplementary Fig. 5A, 5B**), and these shared states were enriched for similar transcription factor signatures (**Supplementary Fig. 5C, 5D**). Collectively, these findings demonstrate that paclitaxel resistance in ER+ breast cancer is accompanied by extensive reprogramming of transcription factor occupancy, and regulatory states. This reprogramming converges on a PELP1/SRC-3–centered, PR-enriched transcriptional network that promotes CSC-associated gene expression and therapeutic resistance.

### PR and STAT3 cooperate to promote CSC populations in paclitaxel-resistant models

To expand our RNA-seq and CUT&RUN studies, we wanted to identify pathways that may mediate altered transcription factor/coregulator activity. We performed a reverse-phase protein array (RPPA) study to identify relevant signaling pathways in MCF7 TaxR cells involved in CSC phenotypes. MCF7 TaxR cell models were cultured in 2D adherent or 3D tumorsphere conditions. A defined panel of antibodies (MD Anderson Functional Proteomics RPPA Core) was used to profile and compare global changes in phosphorylated and total protein. Hierarchical clustering revealed a distinct cluster of proteins that are differentially expressed in 3D cultured MCF7 TaxR cells, notably including PR and STAT3 (**Fig. 6A, Supplementary Table 6**). STRING pathway analysis (63) was performed for proteins from 3D MCF7 TaxR with fold change > 1.5-fold and indicates pathway enrichment for both PR and STAT3 (**Supplementary Fig. 6A**). In our combined RNA-seq and CUT&RUN studies, PR also emerged as a driver of distinct transcriptional gene programs and genomic binding in paclitaxel-resistant CSCs (**Fig. 2**, **Fig. 4**). Previous studies have demonstrated that PR promotes expansion and survival of CSCs (64–66) and gene programs associated with endocrine resistance, in part through phosphorylation at Ser294 (64). We observe increased Ser294 PR phosphorylation in MCF7 TaxR cells, which is further elevated in 3D tumorsphere conditions (**Supplementary Fig. 6B**). The STAT family of proteins are major downstream effectors of PR signaling in breast cancer (67). Motif analysis revealed that STAT motifs (STAT1, STAT3, STAT5) are enriched at binding sites in MCF7 TaxR PR CUT&RUN samples (**Fig. 6B**). To corroborate these findings to CSC-populations in MCF7 TaxR cells, we performed mass cytometry studies to evaluate signaling responses. The percentage of ALDH+/CD44^hi^/CD24^lo^ defined CSC populations were found to be significantly increased in 3D MCF7 TaxR (51.3% ± 15.1) compared to 3D MCF7 parental (4.6% ± 1.4, p = 0.0004) (**Fig. 6C**); these support our findings in **Fig. 1A** and **1B**. Defined CSC populations expressed low levels of Ki67 (**Fig. 6D**; *red circle, top*) and were found to contain high levels of phosphorylated and total PR in MCF7 TaxR compared to MCF7 parental cells (**Fig. 6D**, *bottom*). Moreover, elevated levels of phosphorylated STAT1, STAT3, and, to a lesser extent, STAT5 were present in defined CSCs in MCF7 TaxR cells (**Fig. 6D**, *bottom*). The arcsin(h) ratio of expression was calculated for PR and STAT3 (**Supplementary Fig. 6C, Supplementary Table 7**) and were found to be significant in 3D MCF7 TaxR compared to 3D MCF7 parental for total PR (0.794 ± 0.20, p = 0.002) and phospho-STAT3 (1.781 ± 0.67, p = 0.010). Western blot analysis confirmed elevated PR protein levels in MCF7 TaxR cells, which are estrogen-independent in 3D culture conditions (**Fig. 6E**).

**Figure 6.**
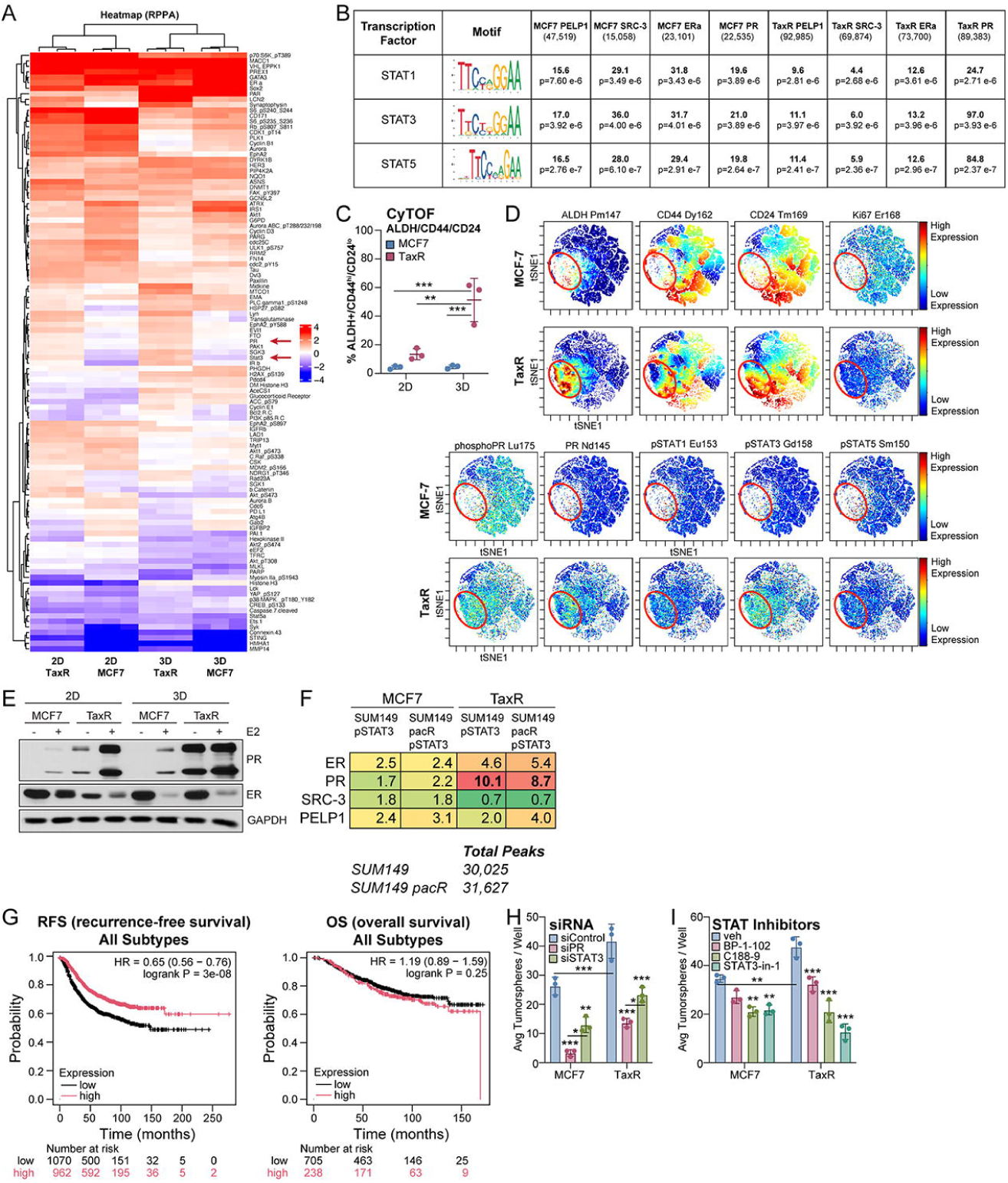
PR and STAT3 signaling cooperate to maintain CSC populations in MCF7 TaxR cells. (**A**) Heatmap of RPPA from MCF7 TaxR cells cultured in 2D and 3D conditions. (**B**) Motif analysis of STAT1, STAT3, and STAT5 for overlapping transcription factors in MCF7 (parental and TaxR) peaks. (**C**) Percentage of ALDH+/CD44^hi^/CD24^lo^ cells from mass cytometry (CyTOF) studies. (**D**) viSNE plots showing single-cell protein expression data. MCF7 parental and TaxR cells cultured in 3D conditions were analyzed by CyTOF for ALDH, CD44, CD24, Ki67, PR (phospho [Ser294] and total), pSTAT1, pSTAT3, and pSTAT5. Breast CSCs are indicated by red circle. (**E**) Western blot of MCF7 TaxR cells comparing 2D (adherent) and 3D (tumorsphere) conditions. Cells were treated with E2 (1 nM; 48 h for 2D, 5 days for 3D). (**F**) Table summarizing percent overlap of CUT&RUN peaks from MCF7 parental and TaxR cells with ChIP-seq study from paclitaxel-resistant SUM149 cells (68). (**G**) RFS (*left*) and OS (*right)* of 62 genes upregulated in TaxR cells and associated with pSTAT3 and PR-binding in all breast cancer subtypes using the KM plotter breast cancer database. (**H**) Primary tumorspheres in MCF7 TaxR cells transfected with siRNA against PR (10 nM) and STAT3 (10 nM). (**I**) Secondary tumorspheres in MCF7 cells treated with veh (DMSO) and STAT3 inhibitors; BP-1-102 (500 nM), C188-9 (500 nM), STAT3-in-1 (500 nM). Graphed data represent the mean ± SD (n = 3), unless otherwise indicated. * p < 0.05, ** p < 0.01, *** p < 0.001.

Given the robust increase in STAT3 protein levels (**Fig. 6A**), STAT3 DNA binding motifs within the PR CUT&RUN data (**Fig. 6B**), and p-STAT3 levels within CSC populations in MCF7 TaxR cells (**Fig. 6D**), we aimed to determine if the STAT3 motif enrichment observed in our data was consistent with previously published models of paclitaxel resistance. In doing so, we analyzed established pSTAT3 ChIP-seq datasets, generated from parental and paclitaxel-resistant SUM149 cells (68), using the same parameters as our CUT&RUN datasets, and performed a baseline peak overlap comparison. The percentage overlap with our CUT&RUN data in MCF7 parental and TaxR cells is summarized in **Fig. 6F**. Notably, the most overlap was observed between pSTAT3 and the PR CUT&RUN in the MCF7 TaxR cells. We identified 62 genes that were upregulated in TaxR cells and associated with pSTAT3 and PR binding in the ChIP-seq and CUT&RUN data, respectively (**Supplementary Table 8**). Kaplan-Meier Plotter was used to assess OS and RFS in breast cancer. Interestingly, while there was no difference in OS between high and low expressing groups, there was an increase in RFS for patients with tumors expressing high levels of these genes (**Fig. 6G**).

To evaluate the impact of genetic knockdown on CSC biology, we modulated PR and STAT3 using siRNA. Western blot analysis showed that PR (**Supplementary Fig. 6D**) and STAT3 (**Supplementary Fig. 6E**) expression levels are reduced following expression of siRNA in MCF7 parental and TaxR cells. Knockdown of PR significantly reduced tumorsphere formation in MCF7 parental (87.3% decrease) and TaxR (67.2% decrease) cells to a greater extent than STAT3 (MCF7 parental, 50.6% decrease; TaxR, 44.0% decrease) relative to their respective non-targeting siControls (**Fig. 6H**). We next performed tumorsphere assays and treated MCF7 parental and TaxR cells with STAT3 inhibitors (BP-1-102, C188-9, STAT3-in-1) to determine if blocking STAT3 activity impacted CSC biology. STAT3 was selected over STAT1 and STAT5 based on our RPPA, motif analysis, and mass cytometry results (**Fig. 6A, 6B, 6D**). All STAT3 inhibitors tested exhibited a significant effect on MCF7 TaxR tumorsphere formation, with STAT3-in-1 resulting in the highest levels of reduction (73.4% decrease) (**Fig. 6I**). These studies support the role of PR and STAT3 signaling in promoting CSC phenotypes in paclitaxel-resistant ER+ breast cancer models.

## DISCUSSION

In this study, we demonstrate that paclitaxel resistance in an ER+ breast cancer cell model drives epigenomic and transcriptional reprogramming to drive CSC survival and expansion. Within CSC populations, TaxR cells gain PR and STAT3 activity while retaining ER signaling. While MCF7 parental and TaxR cells maintain comparable baseline ER expression, TaxR models under 3D tumorsphere conditions exhibit pronounced elevations in PR protein levels, Ser294 phosphorylation, and STAT3 activation (i.e., phosphorylated STAT3). Targeting of either PR or STAT3 with siRNA-mediated knockdown or small-molecule inhibition disrupted 3D tumorsphere formation in TaxR cells, underscoring the necessity of this transcription factor network for CSC maintenance.

CSC activity is elevated following endocrine therapy (20,21) or chemotherapy (22). CDK4/6 (69–71) and PI3K/AKT/mTOR inhibitors (72) can reduce CSCs, but resistance to these targeted therapies will ultimately emerge. This underscores the need to identify the factors and pathways that contribute to CSCs to overcome therapy resistance. For example, analysis from our gene expression studies indicated enrichment of pathways involved in the interferon immune response (alpha or gamma) and STAT signaling in 3D cultured MCF7 TaxR cells (**Fig. 2C**) and in the 114 shared gene list derived from the 3D MCF7 TaxR and 3D MCF7 Cyto PELP1 comparison (**Fig. 3D**, *right*). Separate studies have shown interferon signaling contributes to chemotherapy resistance by promoting cancer cell stemness in breast cancer models (73,74). In our previous studies, interferon and STAT3 pathways were also found to be upregulated in 3D MCF7 Cyto PELP1 but not in MCF7 WT PELP1 cells (3D WT PELP1 x 3D Cyto PELP1 comparison (11), suggesting that interferon and STAT pathways may be a PELP1-driven phenotype in the context of paclitaxel resistance. Studies from other groups and ours have also linked cytoplasmic PELP1 to the inflammatory response (75,76).

STAT3 was a key upstream regulator identified from IPA performed on the 114 shared gene list (**Fig. 3C**, *right*) derived from the 3D MCF7 TaxR x 3D MCF7 Cyto PELP1 comparison (**Fig. 3B, Supplementary Table 4**). STAT3 activation is a key factor involved in maintaining the properties of breast CSCs (68,77). PELP1 is an interacting protein of STAT3 and has been shown to play key roles in growth factor-mediated STAT3 activation (78). We have previously shown that PELP1 scaffolds ER and PR transcriptional complexes to enhance estrogen response in ER+ breast cancer cells through PR crosstalk (62). Given that STATs are downstream effectors of PR signaling in breast cancer, PELP1 may act as a scaffolding protein to promote PR/STAT3 pathway events such as CSC expansion and therapy resistance.

A central finding of our ATAC-seq and CUT&RUN analyses is that paclitaxel resistance does not merely alter the expression of nuclear receptors and coregulators but also alters chromatin accessibility and redirects the genomic binding profiles of ER, PR, PELP1 and SRC-3. Motif enrichment within PR binding sites in TaxR cells revealed strong co-occupancy of STAT motifs, aligning with previously reported pSTAT3 ChIP-seq datasets in an ER/PR-negative paclitaxel-resistant inflammatory breast cancer model (68). This physical and functional convergence at chromatin is consistent with PR and STAT3 act synergistically to promote self-renewal and therapy resistance. CUT&RUN profiling of the transcriptional coregulators PELP1 and SRC-3 demonstrated widespread genomic redistribution rather than global gain or loss of signal. Integrating these CUT&RUN peak profiles with RNA-seq confirmed that PELP1 genomic re-localization predominantly correlates with transcriptional activation, most notably upregulating classic drug efflux transporters ABCB1 and ABCB4, which likely drives paclitaxel resistance in this model. PELP1 is a known driver of endocrine therapy resistance in ER+ breast cancer (6) and has also been shown to play a role in chemotherapy response in TNBC (79,80). As our previous studies showed (11), we did observe an enrichment in PELP1-SRC-3 co-occupancy in our MCF7 TaxR CUT&RUN data compared to MCF7 parental cells (**Fig 4H**), supporting our hypothesis that PELP1-SRC-3 complexes are enriched in therapy-resistant ER+ breast cancer cells.

Our epigenomic integration using ChromHMM further reinforces this transcription factor coregulator reprogramming (**Fig. 5**). TaxR cells undergo a transition from a canonical ER/PR/PELP1/SRC-3 driven transcriptional (State 8 in MCF7 parental cells) to distinct transcriptional states (States 5 and 9) that are abundant for PELP1 (State 5) or PELP1/SRC-3/ER complexes (State 9). MCF7 parental State 8 is enriched for Hallmark pathways that associate with proliferation and metabolism (**Supplementary Figure 4A**), while TaxR State 9 is enriched for Hallmark pathways associated with intracellular signaling (**Supplementary Figure 4B**). Notably, these TaxR chromatin states mirror the epigenomic landscapes observed in cytoplasmic PELP1 models far more closely than those of wild-type nuclear PELP1 cells. This similarity implies that altered coregulator complexes recapitulate a therapy-resistant epigenomic state capable of sustaining CSC populations.

Intraductal (MIND) xenografts revealed a striking decoupling of primary tumor growth and dissemination capacity. TaxR cells yielded smaller primary intraductal lesions compared to MCF7 parental cells yet exhibited a markedly higher number of circulating tumor cells (CTCs) into the host circulation. This phenotype exemplifies the biology of chemo-resistant stem-like populations, which frequently favor slow-cycling, survival-oriented states at the primary site while retaining a heightened propensity for systemic dissemination and latent metastatic colonization. Thus, TaxR MIND could be a valuable model for targeting this slowly proliferative population of cells.

Notably, we identified a 20-gene signature upregulated in MCF7 TaxR cells that is associated with worse RFS and OS in breast cancer (**Fig. 2F**). Alternatively, when assessing a 100 gene signature of overlapping TaxR and cyto-PELP1 upregulated genes (**Fig. 3H**), or a 62-gene signature of PR/pSTAT3 regulated genes (**Fig. 6G**) found upregulated in TaxR cells, we unexpectedly observed an increase in RFS and no effect on OS in breast cancer patient cohorts. This paradox likely reflects the distinction between bulk transcriptomic profiling and rare CSC sub-populations. The 100 gene signature from the overlapping TaxR and cyto-PELP1 models encompasses broader stress, inflammatory, and interferon-stimulated pathways. When measured across heterogeneous bulk tumor tissue, high expression of these pathways often reflects active anti-tumor immune responses or indolent differentiation states that associate favorably with overall patient prognosis. In contrast, the more concise 20-gene panel specifically captures the functional machinery required for acute drug efflux and survival under chemotherapy pressure. The ultimate utility of the TaxR CSC-enriched gene programs will need to be validated in human tissue samples enriched for CSC populations.

## CONCLUSIONS

In summary, these findings highlight nuclear receptor and coregulator reprogramming as a driver of paclitaxel resistance and metastatic potential. Disrupting upstream convergence nodes such as the PR/STAT3 interface, rather than single downstream effectors, represents a promising strategy to eradicate latent chemo-resistant CSC populations and mitigate metastatic recurrence in breast cancer.

## DECLARATIONS

### ETHICS APPROVAL AND CONSENT TO PARTICIPATE

Not applicable.

### CONSENT FOR PUBLICATION

Not applicable.

### AVAILABILITY OF DATA AND MATERIALS

The datasets supporting the conclusions of this article are available in the GEO repository. GEO accession numbers: GSE354467, GSE354289, GSE159263, GSE159275. Processed RPPA data is shown in **Supplementary Table 9**.

### AUTHOR CONTRIBUTIONS

THT, KMH, MLA, FID, KEN-O, MC, ARD, JHO performed the experiments and analyzed results. RA, MCT, NAT performed bioinformatics analyses. ARD and NEG provided critical feedback. THT, RA, CoDS, JHO wrote the manuscript. THT, ZS, CAL, CoDS, JHO designed and supervised the study.

## ACKNOWLEDGEMENTS

This work was supported by resources and staff at the University of Minnesota Genomics Core (UMGC), University Imaging Centers (UIC), and the University Flow Cytometry Resource (UFCR). We thank Angela K. Spartz (University of Minnesota) for her critical reading of this manuscript.

