## Supplemental material for "Transcriptional and epigenomic landscape of a CSC-enriched paclitaxel-resistant ER+ breast cancer cell line"

### SUPPLEMENTARY MATERIAL

#### SUPPLEMENTARY FIGURES AND LEGENDS

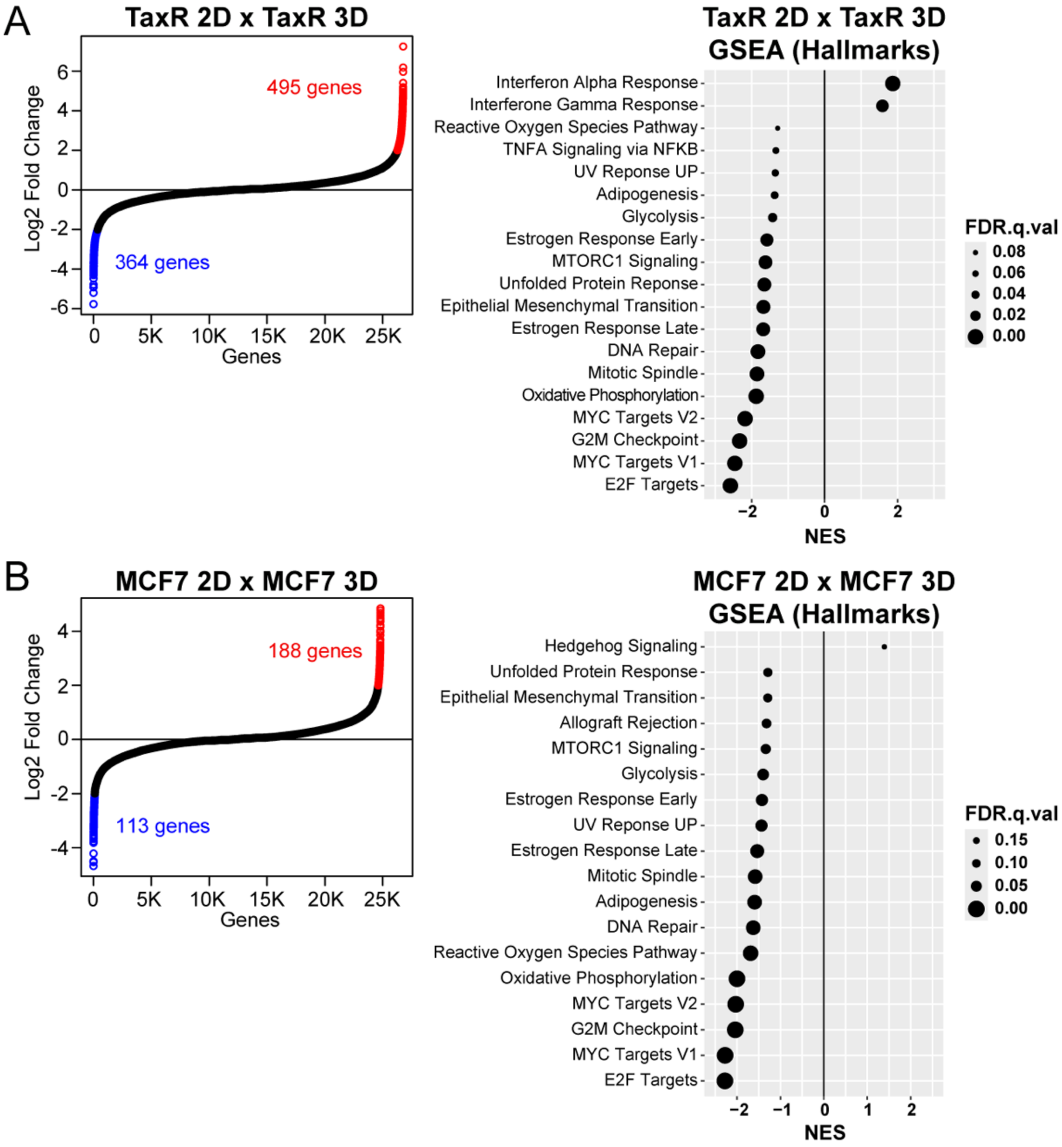



**Supplementary Figure 1.** (**A**) S-plot showing differentially expressed genes (*left*) and GSEA (Hallmarks) dot plot showing differentially regulated pathways (*right*) in 2D MCF7 TaxR versus 3D MCF7 TaxR. (**B**) S-plot showing differentially expressed genes (*left*) and GSEA (Hallmarks) dot plot showing differentially regulated pathways (*right*) in 2D MCF7 versus 3D MCF7.

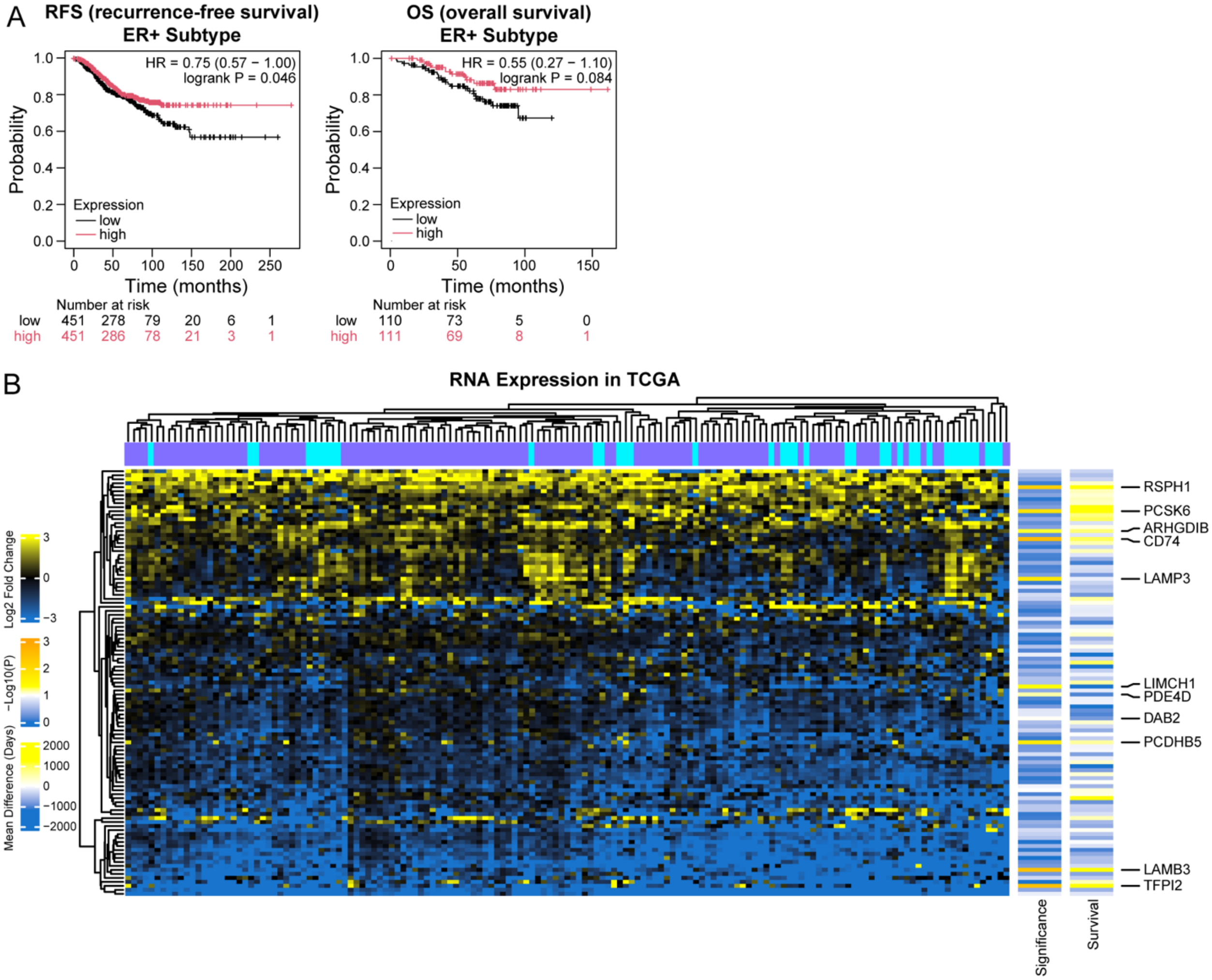



**Supplementary Figure 2.** (**A**) RFS (*left*) and OS (*right*) of top 100 3D MCF7 TaxR genes overlapping with 3D MCF7 Cyto PELP1 in ER+ subtype using the Kaplan-Meier plotter breast cancer database. (**B**) RNA expression of 114 overlapping gene list from 3D MCF7 Cyto PELP1 versus 3D MCF7 TaxR in TCGA.

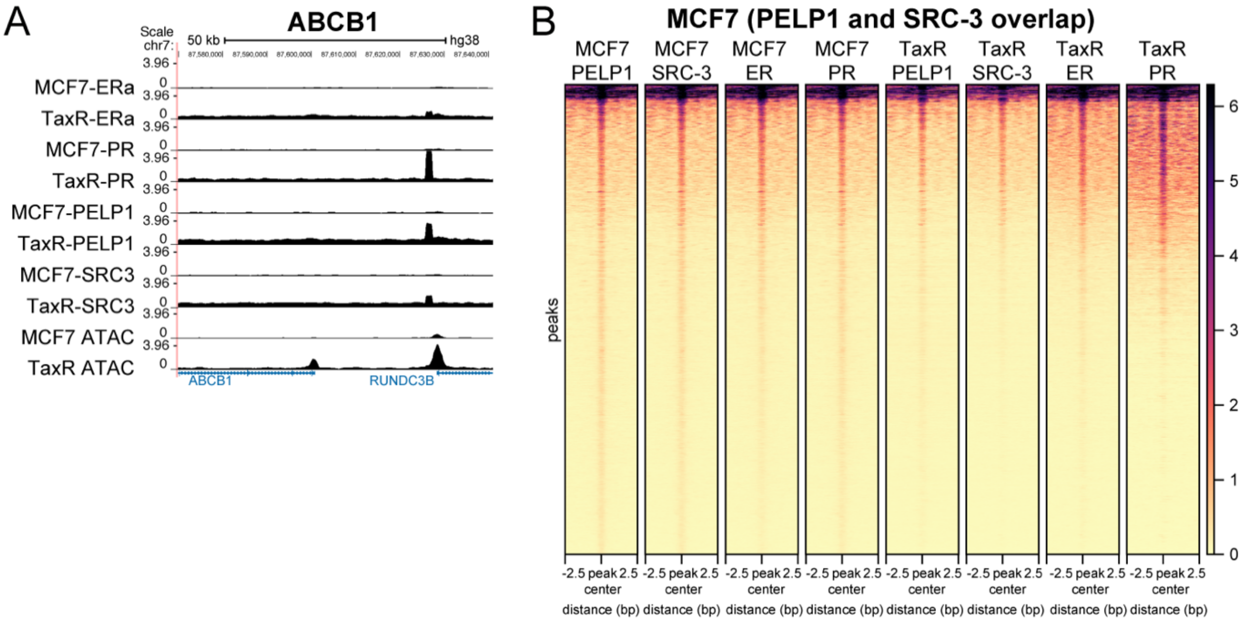


**Supplementary Figure 3.** (**A**) Genome browser tracks for ABCB1. (**B**) Density plots showing overlap for PELP1 and SRC-3 peaks in MCF7 binding sites.

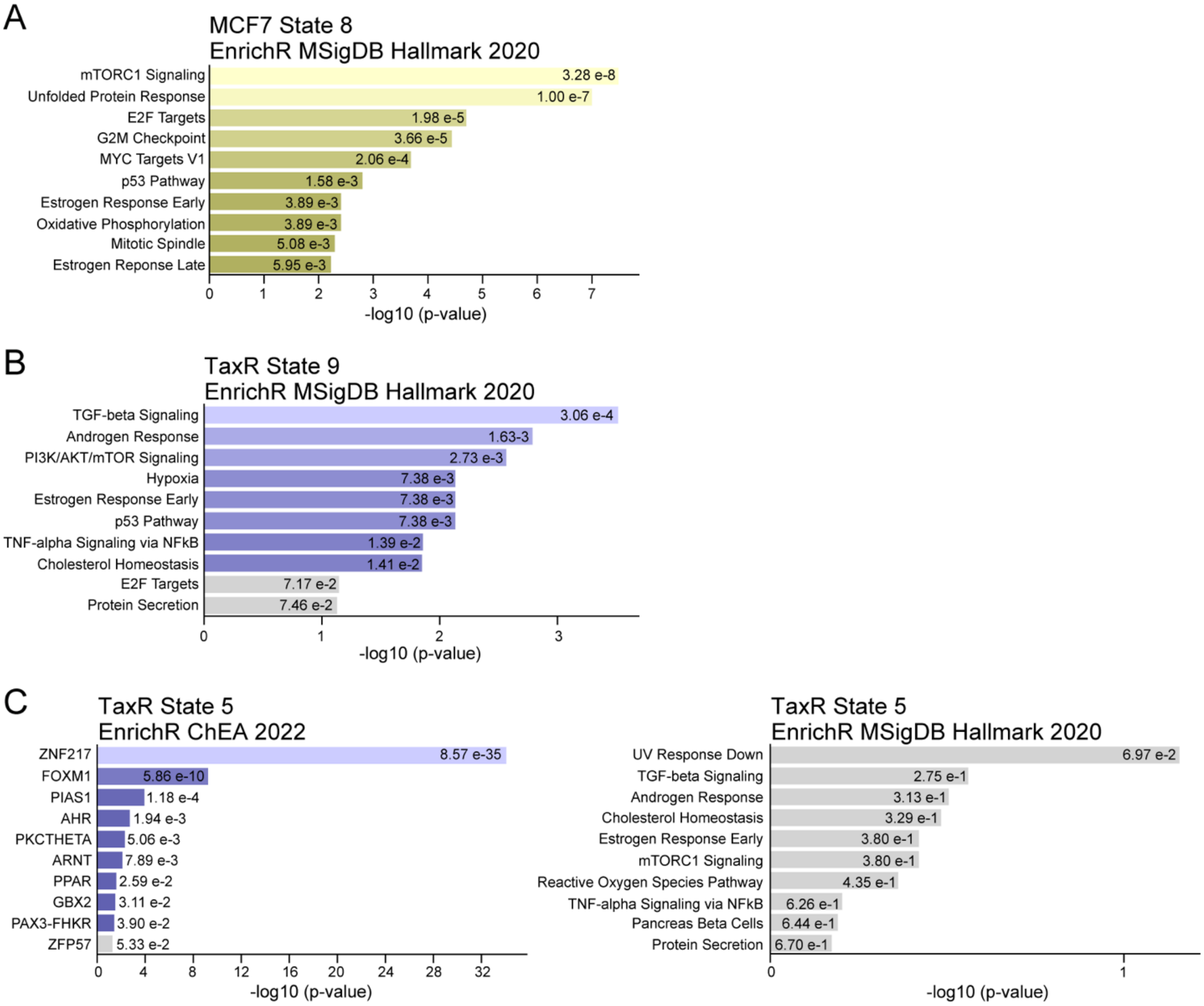


**Supplementary Figure 4.** EnrichR analysis of ChromHMM (**A**) MCF7 State 8, (**B**) TaxR State 9, and (**C**) TaxR State 5.

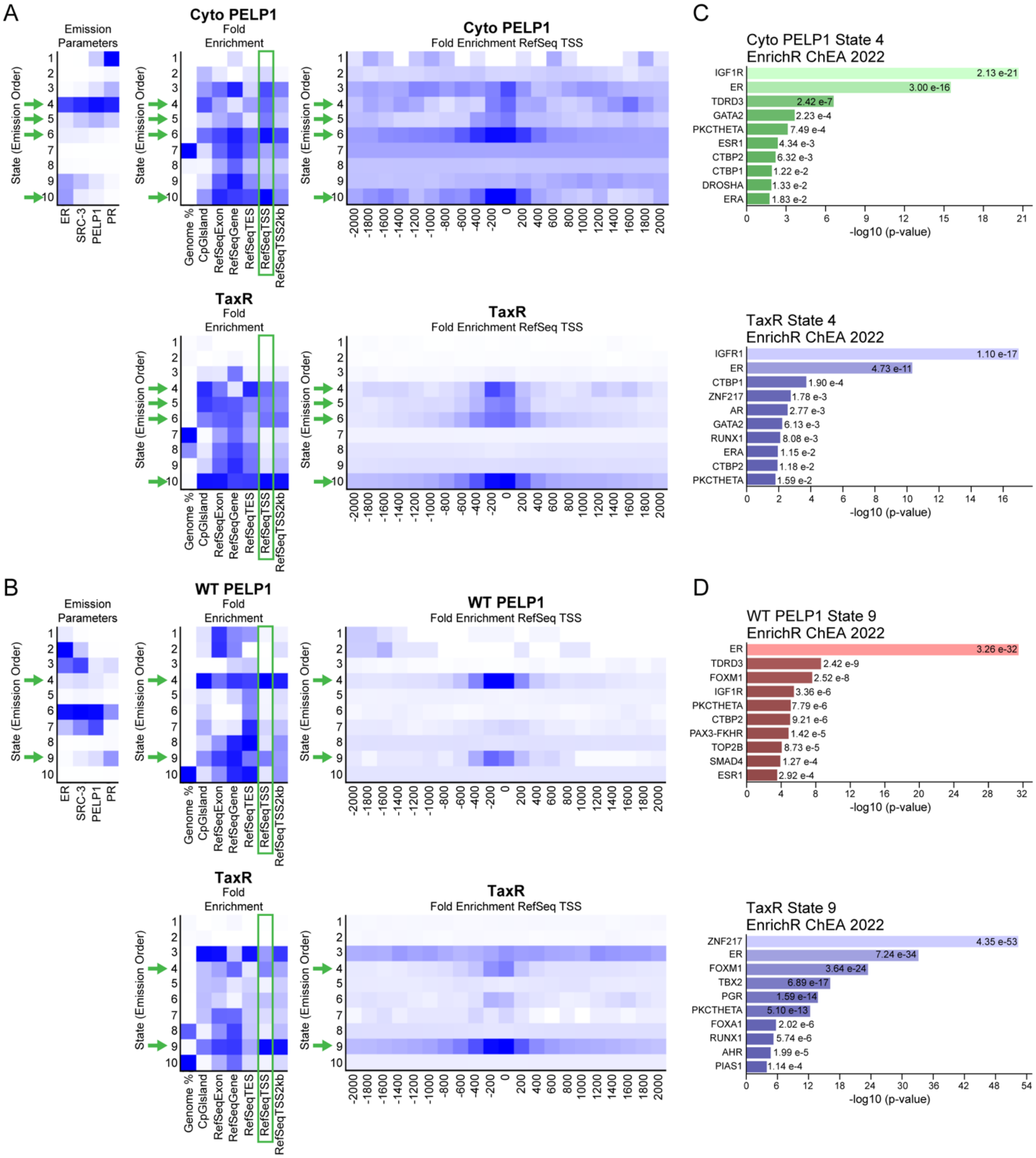



**Supplementary Figure 5.** Distinct transcription factor/coregulator states in MCF7 PELP1 and MCF7 TaxR models. ChromHMM analysis for (**A**) MCF7 Cyto PELP1 and MCF7 TaxR and (**B**) MCF7 WT PELP1 and MCF7 TaxR. EnrichR analysis of ChromHMM (**C**) MCF7 Cyto PELP1 and

MCF7 TaxR State 4 and (**D**) MCF7 WT PELP1 and MCF7 TaxR State 9. Green arrows indicate states associated with TSS.

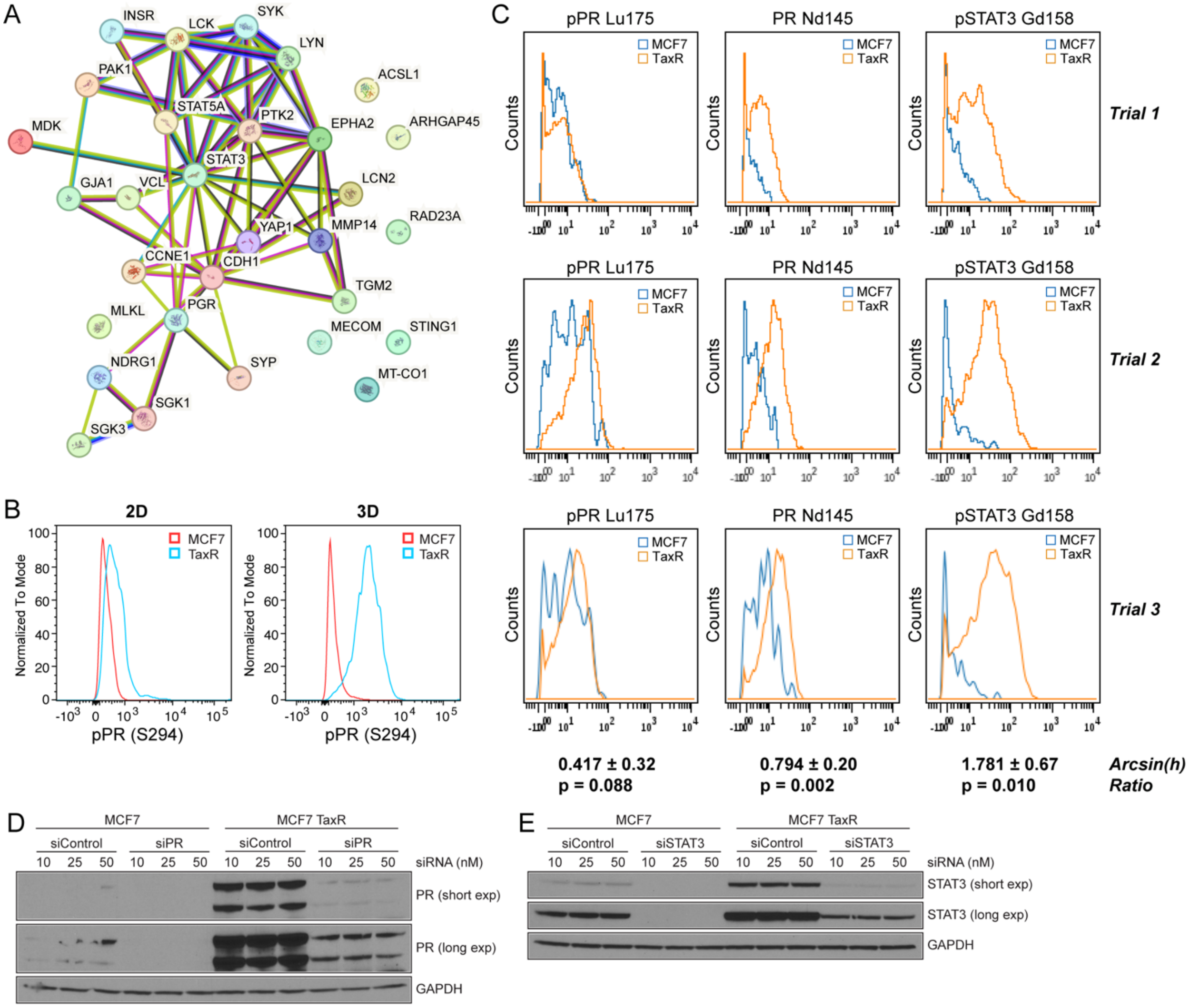


**Supplementary Figure 6.** (**A**) STRING pathway analysis from RPPA (3D MCF7 versus 3D MCF7 TaxR). (**B**) Histogram of PR phosphorylation levels at Ser294 in MCF7 TaxR cells in 2D (adherent) and 3D (tumorsphere) samples. Phospho-PR (Ser294) levels were measured by flow cytometry. (**C**) Histograms and arcsin(h) ratios of expression in 3D MCF7 TaxR (relative to 3D MCF7 parental) for phospho-PR (Ser294), total PR, and phospho-STAT3 levels in CyTOF studies (3 trials total). The arcsin(h) ratio is the standard metric for comparison of CyTOF data. Western blot of MCF7 TaxR cells with siRNA knockdown of (**D**) PR and (**E**) STAT3. siRNA was transfected at the indicated concentrations.

### SUPPLEMENTARY TABLES

**Supplementary Table 1.** Per library sequencing depth and FriP for CUT&RUN.

**Supplementary Table 2.** IPA analysis of DEGs from 3D/2D MCF7 TaxR comparison for upstream regulators, causal networks, and canonical pathways.

**Supplementary Table 3.** Gene lists of published gene signatures (7 total).

**Supplementary Table 4.** Gene list of 114 overlapping genes from 3D MCF7 Cyto PELP1 versus 3D MCF7 TaxR.

**Supplementary Table 5.** IPA analysis showing upstream regulators from 114 overlapping genes from 3D MCF7 Cyto PELP1 versus 3D MCF7 TaxR.

**Supplementary Table 6.** RPPA fold changes

**Supplementary Table 7.** Arcsin(h) ratios of expression in 3D MCF7 TaxR relative to 3D MCF7 parent, and antibodies used in CyTOF studies.

**Supplementary Table 8.** 62 genes from **Fig. 6G**

**Supplementary Table 9.** Processed RPPA data.

### SUPPLEMENTARY MATERIAL

#### UNPROCESSED ORIGINAL IMAGES OF WESTERN BLOTS (SCANNED FILMS)

### Figure 6E

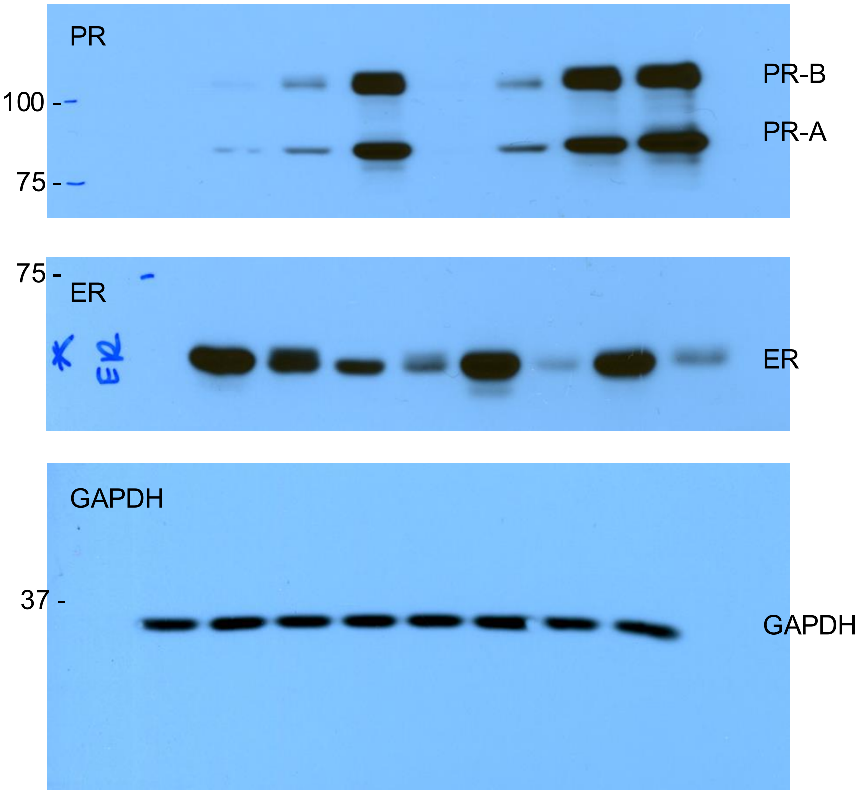

### Supplementary Figure 6D

PR (short exposure)

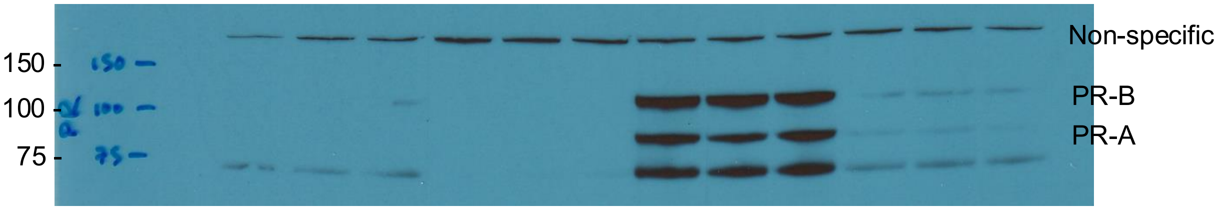


PR (long exposure)

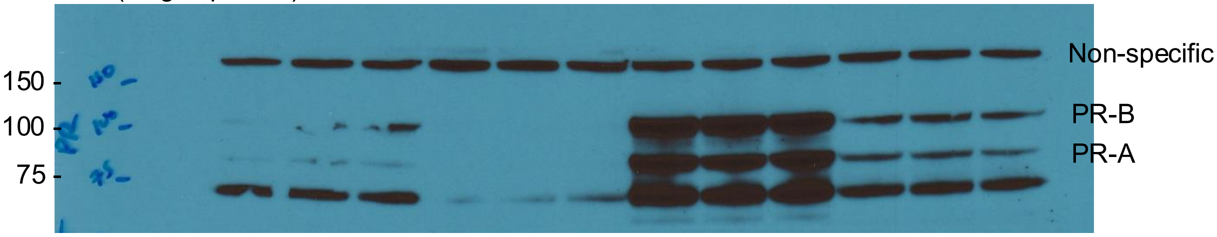


GAPDH

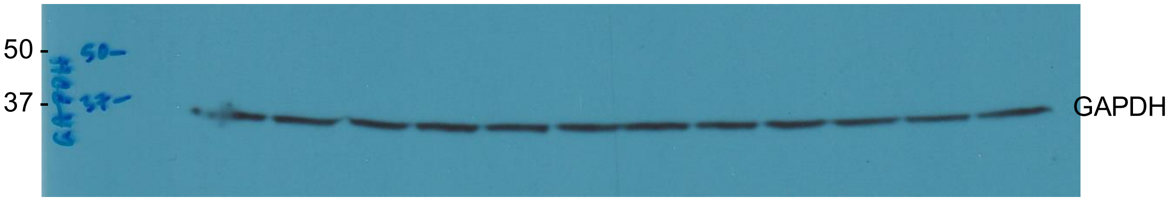

### Supplementary Figure 6E

STAT3 (short exposure)

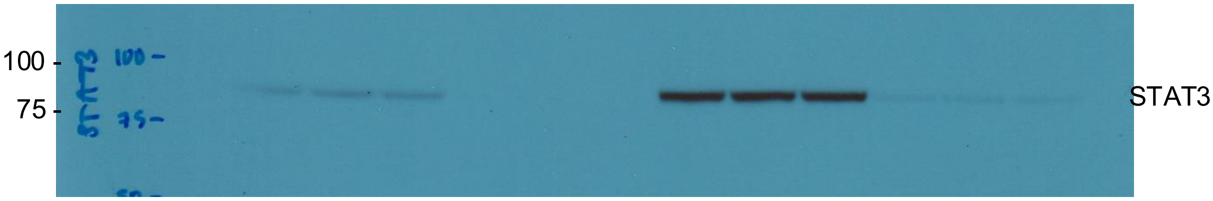


STAT3 (long exposure)

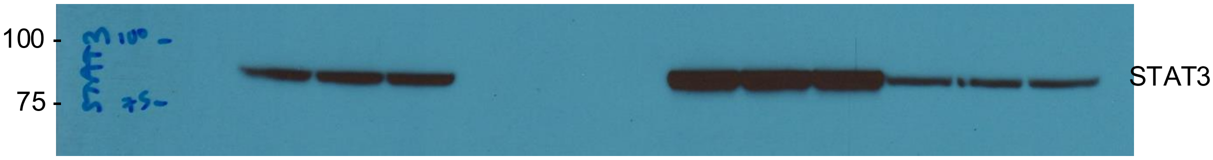


GAPDH

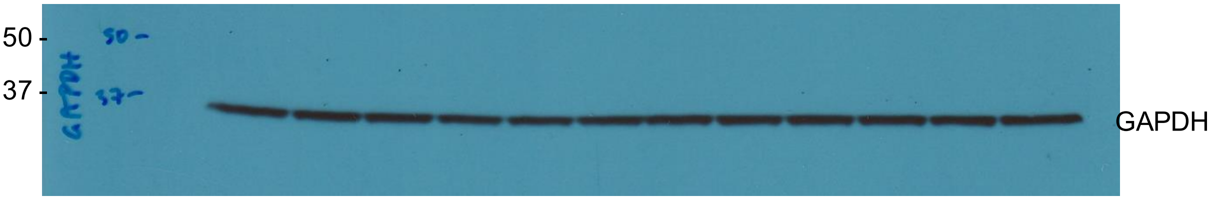
